# Cell cycle-coupled eIF6 phosphorylation governs ribosomal subunit balance and mitotic exit

**DOI:** 10.64898/2026.12.30.776106

**Authors:** Poonam Roshan, Sinthyia Ahmed, Abigail Kohlberg, Juheon Kwon, Shruti Upreti, Liuyi Zheng, Sonali Arora, Yuqi Wang, Andrew C. Hsieh, Zhenguo Lin, Sofia Origanti

## Abstract

Maintenance of ribosomal homeostasis throughout the cell cycle is critical for unperturbed cell division. However, the cell cycle-dependent mechanisms that regulate subunit assembly factors, particularly those engaged in late-stage maturation are poorly understood. Here, we show that S239 phosphorylation of eIF6, a ribosome anti-association factor, is coupled to the cell cycle. S239 phosphorylation preserves 60S subunit access and global translation across interphase and mitosis. Loss of S239 phosphorylation markedly alters the equilibrium between 60S-bound and free eIF6, which limits 60S recruitment into translation. Rewiring of the mitotic proteome compensates for subunit joining defects through a reciprocal decrease in 40S levels. Disrupting the re-binding of eIF6 to free 60S impairs efficient recycling with increased ribosome stalling at 3’UTRs. We also uncover Aurora-A kinase as a key cell cycle regulator of S239 phosphorylation. Altered ribosomal subunit stoichiometry and translation attenuation in the phosphodead mutants lead to mitotic exit defects with an increase in binucleate cells and mitotic catastrophe. The intersection of cell cycle and phospho-regulation of eIF6 correlates with high eIF6 and Aurora-A levels in aggressive cancers. Our findings showcase eIF6-S239 phosphorylation as a key regulator of 60S subunit access and translation that is crucial for the faithful completion of cytokinesis.

## Introduction

Assembly of the ribosomal subunits into mature, translationally competent states requires several hundred *trans*-acting factors^1–8^. Eukaryotic translation initiation factor-6 (eIF6) is an essential 60S assembly factor that is bound to the 60S throughout the assembly pathway spanning the nucleolus, nucleus and cytoplasm^9–14^. eIF6 is released from the 60S subunit once the final mature state of 60S is probed by the surveillance factor-SBDS in the cytoplasm^9,10,15–17^. After the successful incorporation of RPL10 in the 60S subunit to complete the peptidyl transferase center, SBDS coordinates with the EFL1-GTPase to release eIF6 from the mature 60S^7,9,10,15–22^. Since eIF6 sterically disrupts the inter-subunit bridges, its release from 60S is crucial to permit the joining of 60S and 40S subunits, and to initiate translation^9–12,15,16^. Release of eIF6, thus serves as a critical licensing event that ensures only the mature and translationally fit 60S subunits engage in translation.

eIF6 sequesters free 60S subunits in the cell^23^. eIF6 re-associates with 60S post-termination and with 60S subunits stalled as part of the ribosome quality control pathway^23,24^. EFL1 and SBDS seem to be sufficient to release eIF6 from distinct functional states of the 60S subunit^15,16,23^. Mutations in SBDS or EFL1 associated with Shwachman-Diamond syndrome, impair release of eIF6 from the 60S, resulting in subunit joining defects and translation attenuation^10,22,25,26^. eIF6 is also deregulated in cancers and its high expression is associated with a poor prognosis^27–33^. eIF6 is overexpressed in several cancer types including colon, breast, bladder, and lung cancers^27–34^. Heterozygous knockout of eIF6 limits oncogenic transformation and delays myc-induced lymphomagenesis^27–29,35^. Since partial loss of eIF6 delays tumorigenesis without markedly affecting normal growth and basal translation rates, it presents eIF6 as a potent cancer therapeutic target^27–29,35^. However, the factors that regulate eIF6 expression and activity warrant further investigation.

The C-terminal residues of eIF6 play an important role in regulating eIF6 (**Figure 1A**)^11^. Phosphorylation of the Ser-235 site in the C-tail is induced in response to mitogens^11,36^. S235-phosphorylation is important for sustaining global translation rates and proliferation^11,36^. Loss of S235 phosphorylation limits oncogene-driven tumorigenesis^29^. Besides the S235 site, we previously uncovered that the C-tail of eIF6 is phosphorylated at multiple sites (S239, S243 and T231) under serum starvation conditions^37^. The S239/S243 sites were also captured by mass spectrometry of serum-starved cells^37^. C-tail phosphorylation of eIF6 was important for cells to adapt to starvation by preserving basal translation rates^37^. However, the precise mechanism through which multi-site phosphorylation of the C-tail regulates eIF6 remains unclear. Besides stress, phosphorylation of the C-tail, specifically the S239 phosphosite, has been linked to cell cycle status by global phosphoproteomic studies^38–41^. eIF6 is highly expressed in cycling cells such as the intestinal crypts, and in highly proliferative cancerous states^30,31,33,34^. In addition, we recently uncovered that eIF6 is important for mitotic progression^33^. Targeting eIF6 and 60S-subunit interactions through the N106S-eIF6 (homozygous knock-in) mutation in HCT116 cells (**Figure 1A**), significantly delayed mitotic exit and resulted in mitotic catastrophe^33,42^.

**Figure 1.**
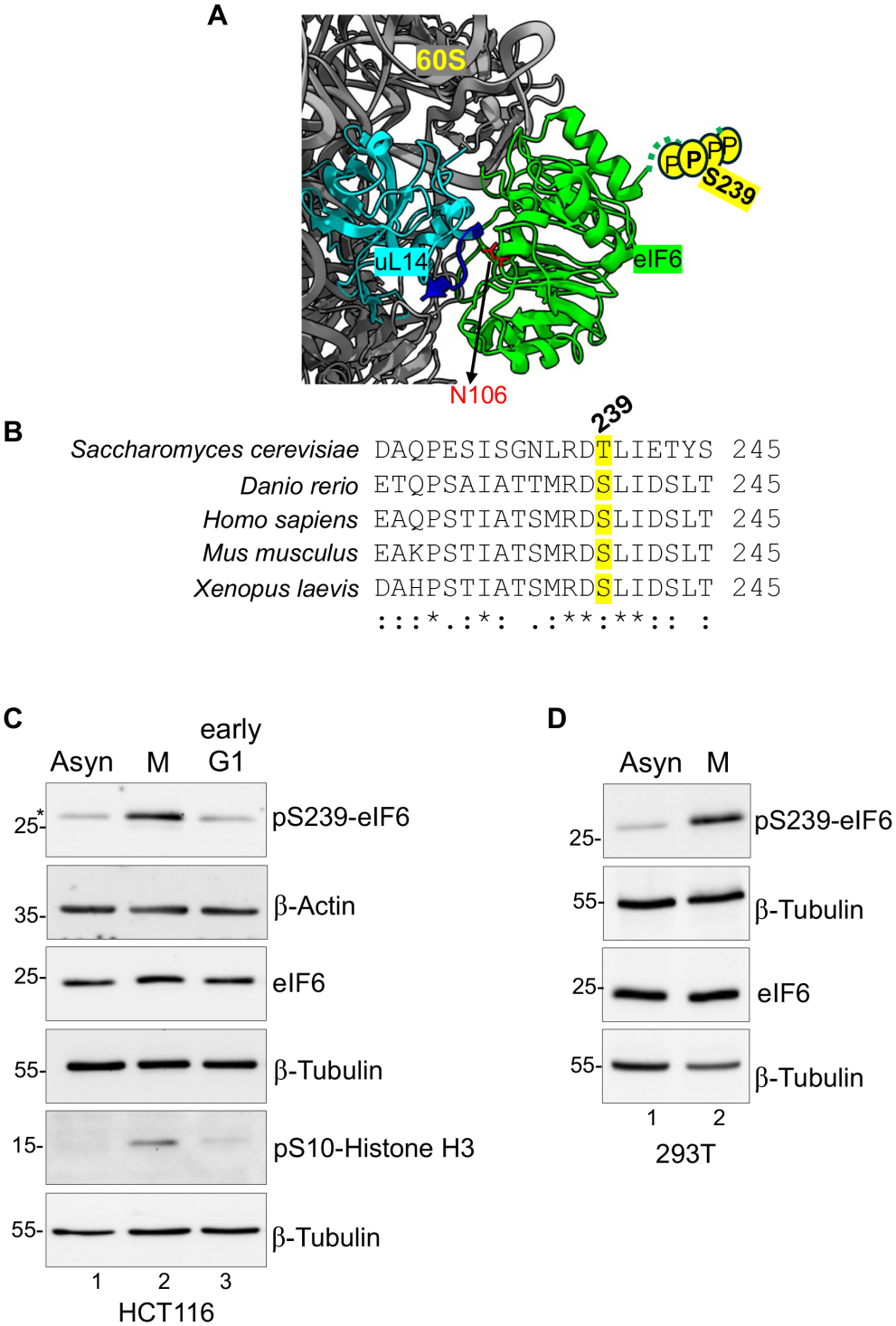
Basal and mitosis-induced S239 phosphorylation of eIF6. **A**) Structure of human 60S ribosomal subunit showcasing the interaction interface between eIF6 (green) and the 8-terminal residues (dark blue) of uL14 (RPL23) (light blue). A key reciprocal site of interaction – N106 in eIF6 is indicated in red. Multiple sites of phosphorylation in the C-terminus of eIF6 are highlighted (yellow). PDB:7OW7. **B**) Multiple sequence alignment of the 20 C-terminal residues in eIF6 using Clustal Omega depicting highly conserved Ser/Thr-239 site. Asterisks (*) indicate fully conserved residue, colon (:) indicates conservation between groups of strongly similar properties and period (.) indicates conservation between groups of weakly similar properties. **C and D**) Representative western blots indicate phospho-S239 eIF6 levels in asynchronous (Asyn) and mitotic (M) HCT116 cells (**C**) and 293T cells (**D**), probed using custom anti-phospho-S239 eIF6 antibody (Genscript). Cells synchronized in mitosis (M) with nocodazole (75ng/ml) for 18hours, collected by shake-off method and released for 3 hours into early G1 phase (lane 3, C). β-Actin and β-Tubulin probed as loading controls and phosphoS10-Histone H3 probed as mitotic marker. Asterisk (*) in C. indicates a slower migrating form of eIF6 detected by the phospho-S239 antibody. Data represent three independent experiments. Molecular weight markers (kDa) denoted on all blots.

Studies thus far, allude to a nuanced cell cycle-specific regulation of eIF6. However, the mode of eIF6 regulation and its influence on ribosomal subunit-fates during cell cycle progression remains unknown. Ribosome biogenesis and translation are tightly coordinated with the cell cycle^8,43–57^. During the interphase of cell cycle, ribosome synthesis and protein synthesis are highly active^8,43–54^. A network of growth signaling and cell cycle kinases ensure robust ribosomal transcription during interphase to meet the growth demands of the G1 and G2 phases^8,43–54^. However, both ribosome synthesis and global protein synthesis are repressed in mitosis^8,43–54^. Mechanisms regulating mitotic ribosomal homeostasis are intriguing, particularly in higher eukaryotes, where the nuclear envelope breaks down^43,58^. Loss of a nuclear envelope barrier in mitosis results in convergence of cytoplasmic and nuclear components, followed by nuclear and nucleolar reassembly as cells exit mitosis^43,51,53,58,59^. How ribosomal subunits are regulated during this “open mitosis” in higher eukaryotes remains unclear. In addition, how the regulation of ribosome assembly factors, specifically eIF6, is coordinated with ribosomal flux across interphase and mitosis is poorly understood.

To determine the cell cycle-specific regulation of eIF6, we generated and validated a highly specific phospho-S239 antibody. Here, we show that eIF6-S239 is phosphorylated in cycling cells, which is highly induced in mitosis. eIF6-S239 phosphorylation is restricted to the cytoplasm and maintains the free pool of eIF6 that is not bound to the 60S subunit. Our results reveal a crucial role of eIF6 phosphorylation in preserving ribosomal subunit balance and translation rates across interphase and mitosis. eIF6 phosphorylation during mitosis is important for the successful completion of cytokinesis. eIF6 phosphorylation in cycling cells depends on Aurora-A kinase, which highlights a context-dependent kinase network that regulates eIF6. High expression of eIF6 and Aurora-A are positively correlated in cancers, which showcases a new mechanism of cell-cycle linked phospho-regulation of eIF6 in cancers.

## Results

To decipher the cell cycle-specific regulation of eIF6, we focused on the S239 phosphosite, since global phosphoproteomic studies have captured mitosis-specific S239 phosphorylation (**Figure 1B**). The S/T 239 site in the C-terminus of eIF6 is highly conserved in eukaryotes (**Figure 1B**). To functionally investigate the S239 phosphosite, we custom generated a highly specific anti-phospho-S239 eIF6 antibody. Specificity of the phospho-S239 antibody was probed by testing for cross-reactivity against the phosphodead S239A mutant clones and the non-phosphorylated recombinant eIF6 protein (discussed in detail along with Figures 3 and 9). The phospho-S239 antibody recognized a slower migrating species of eIF6 on SDS-PAGE (above 25kDa) relative to the pan eIF6 antibody (**Figure 1C**). A similar mobility shift in the phosphorylated form was previously observed for the recombinant eIF6-S239E phosphomimic protein^42^. These results confirm that the phospho-S239 antibody is specific to the phosphorylated form of eIF6.

eIF6-S239 is basally phosphorylated in the asynchronous colon carcinoma-HCT116 cell line (**Figure 1C**). We have shown previously that more than 95% of the asynchronous HCT116 cell population is in interphase^60^, hence we interchangeably refer to the asynchronous population as cells in interphase. S239 phosphorylation is highly induced in cells synchronized in mitosis (**Figure 1C**). Synchronization in mitosis was verified by probing for S10-phosphorylation of

Histone H3, an established mitotic marker. S239 phosphorylation was restored to basal levels once cells were released from mitotic arrest and entered early G1 phase (**Figure 1C**). Similar results were obtained with the 293T cells, which indicates that the cell cycle-coupled eIF6-S239 phosphorylation is not limited to a specific cell type (**Figure 1D**). Besides cycling cells, eIF6-S239 phosphorylation was also observed under conditions of serum starvation in different cell types (**Supplementary Figure 1A**).

To further assess S239 phosphorylation across interphase, cells were synchronized at the G1/S boundary by using double thymidine block and released into S and G2 phases (**Figure 2A**). Synchronization at the G1/S boundary and release from arrest into S and G2 phases was verified in our previous study^60^. Basal S239 phosphorylation in the G1 and S phase of cell cycle progressively increased as cells entered the G2 phase and mitosis (**Figure 2A**). Besides synchronization in mitosis using long-term incubation with nocodazole, S239 phosphorylation was also assessed in cells synchronized in mitosis by other methodologies. Cells were synchronized in

**Figure 2.**
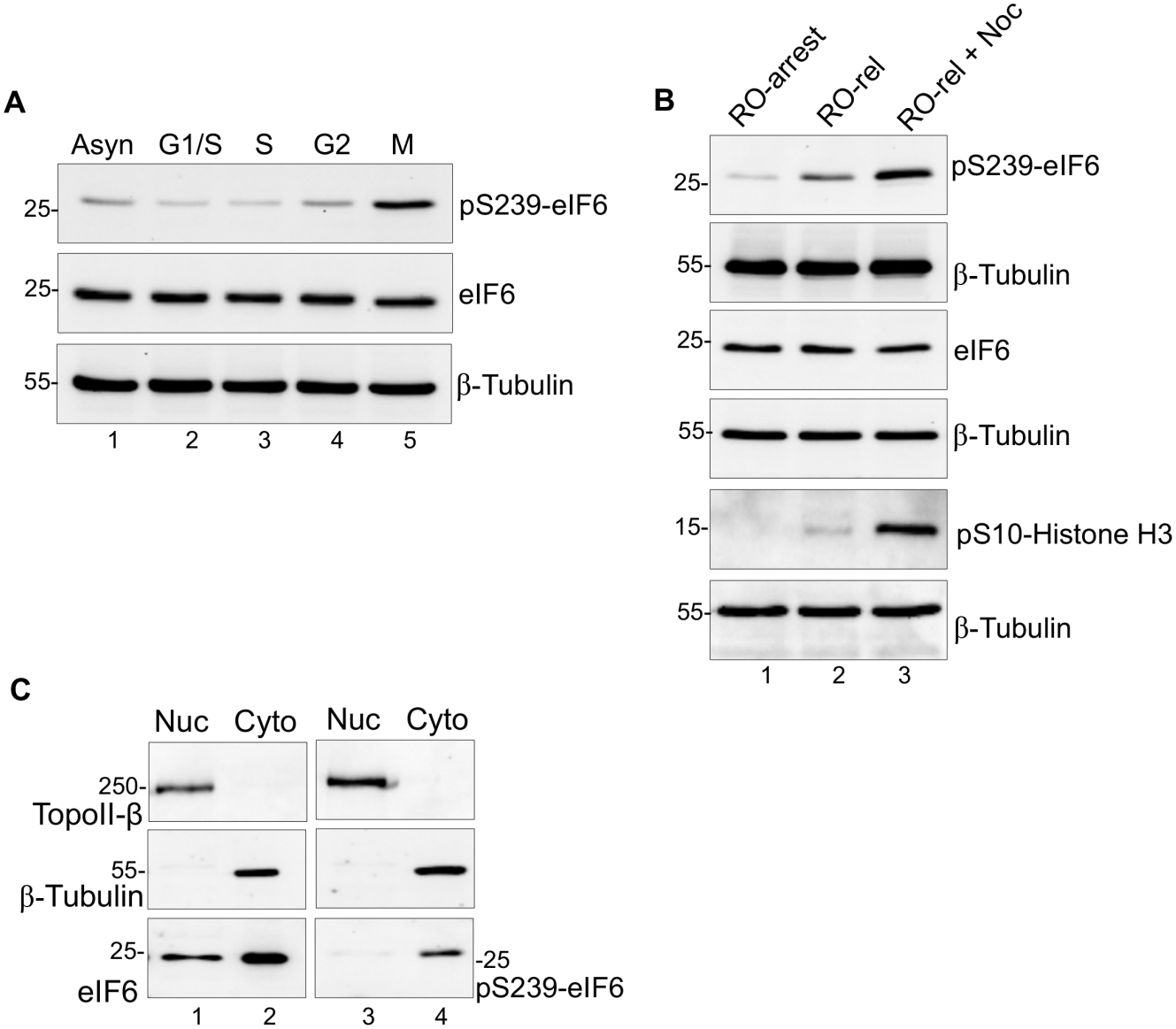
Cell cycle-coupled S239 phosphorylation of eIF6 is restricted to cytoplasm. **A**) Representative western blot of HCT116 cells synchronized at G1/S boundary using double thymidine block and released to progress through cell cycle. Blots were probed with the indicated antibodies. Synchronization in mitosis (M) with nocodazole (75ng/ml) for 18hours and collected by shake-off method. **B**) Western blot represents cells arrested in G2 using 6µM RO-3306 (Cdk1 inhibitor) for 19 hours and released from RO-3306 arrest for 45 min to enter mitosis (lane 2) or released for 5 min and then synchronized in mitosis for short-term (3 hours) using low-dose Nocodazole (50ng/ml) (lane 3). β-Tubulin probed as loading control. **C**) Western blot analysis of nuclear and cytoplasmic fractions of HCT116. Topoisomerase II-β probed as nuclear marker and β-Tubulin probed as cytoplasmic marker. All data in Figure 2 represent three independent experiments. Molecular weight markers (kDa) denoted on all blots.

G2 phase using the Cdk1 inhibitor: RO-3306 and released into mitosis (**Figure 2B**). Around 40% to 50% cells enter mitosis within 45 min of release from RO-3306-mediated arrest^33^ and these cells also showed an increase in S239 phosphorylation (**Figure 2B**). Cells released from the G2 arrest and fully synchronized in mitosis with a short-term (3 hour) incubation with low-dose nocodazole (**Figure 2B**) or synchronized with a milder inhibitor: S-trityl-L-Cysteine (STLC), also showed a similar increase in S239 phosphorylation (**Supplementary Figure 1B**). Intriguingly, although eIF6 is distributed across nucleus and cytoplasm, subcellular fractionation of nuclear and cytoplasmic fractions from asynchronous cells indicated that S239 phosphorylation of eIF6 is restricted to the cytoplasm (**Figure 2C**). Purity of fractions was verified by probing for nuclear-specific (Topoisomerase II-β) and cytoplasmic-specific (β-Tubulin) markers (**Figure 2C**). These results suggest that only a fraction of eIF6 is phosphorylated in the cell.

To determine the functional relevance of cell cycle-specific S239 phosphorylation, we generated homozygous Ser-239-Ala knock-in phosphodead eIF6 clones using CRISPR/Cas9 editing. Two eIF6-S239A clones (C1 and C2) were validated and selected for further analysis (**Figure 3. A and B**). While S239 phosphorylation was detected in the isogenic wildtype (WT) cells, we did not observe any phosphorylation in the asynchronous and mitotic populations of both the phosphodead clones (**Figure 3. A and B**). The absence of S239 phosphorylation in the clones confirmed that the phospho-S239 antibody is highly specific to the S239 site and indicated that the clones are homogenous (**Figure 3. A and B**). Interestingly, loss of S239 phosphorylation decreased total eIF6 levels by ∼40 to 45% relative to WT (**Figure 3. A, B and C**), suggesting that phosphorylation is important to maintain total eIF6 levels throughout the cell cycle. The decrease in eIF6 levels was also verified by probing with another eIF6 antibody (Bethyl) (**Supplementary Figure 2A**). However, not all antibodies recognize the mutants suggesting that modifications to the C-terminus may impede recognition of eIF6 by certain commercial antibodies (**Supplementary Figure 2B**).

Loss of S239 phosphorylation significantly delayed the growth of both clones (**Figure 3D**). To elucidate if the effects on growth are due to translational defects, we measured O-Propargyl-Puromycin (OPP) incorporation (**Figure 3. E and F**). Both clones displayed a marked decrease in OPP incorporation rates relative to WT indicating that translation is inhibited by loss of phosphorylation. The significant decrease in translation rates in the mutants could be attributed to the changes in the levels and activity of other key translation initiation factors: eIF4E, 4EBP1, eIF4G, and eIF2α (**Supplementary Figure 3A, B and C**). However, their total levels and phosphorylation status of eIF4E, 4EBP1 and eIF2α (basal and stress-induced) were similar between WT and mutant (**Supplementary Figure 3A, B and C**). These data suggest that the translation defects in the mutant are primarily attributed to deregulation of eIF6 through loss of phosphorylation.

The translation defects were also verified by polysome profile analysis of cells in interphase (**Figure 4. A, B and C**). There was a marked decrease in the polysome peaks with a concomitant increase in 80S monosome levels in the mutant relative to WT, suggesting that the loss of S239 phosphorylation represses global translation (**Figure 4. A and C**). There was also a significant increase in free 60S levels, with a mild decrease in 40S levels and a slightly wide 40S peak that enhanced the overall 60S/40S subunit ratio (**Figure 4C, Supplementary Figure 3D**).

**Figure 3.**
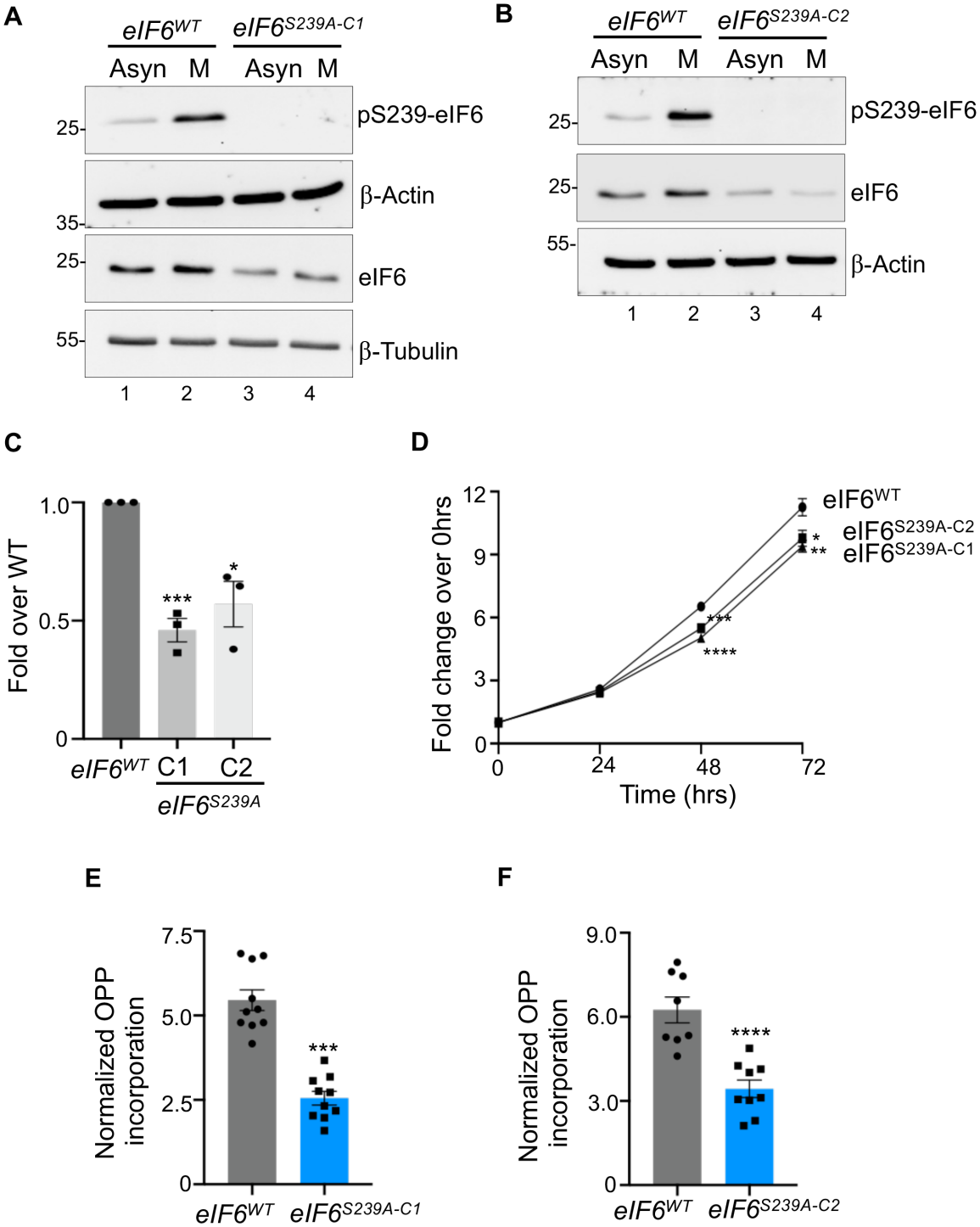
S239 phosphorylation maintains eIF6 levels, cell growth and translation rates. **A and B**) Representative western blot of S239A-eIF6 homozygous knock-in mutant clones (C1 and C2) generated by CRISPR/Cas9-gene editing in HCT116 cells and isogenic WT. Synchronization in mitosis (M) with nocodazole (75ng/ml) for 18hours. Blots probed with the indicated antibodies and highlight phospho-S239-eIF6 antibody specificity. **C**). Quantitation of total eIF6 levels in asynchronous (Asyn) cells represented in A and B., normalized to loading control and plotted as a fold over WT. Data represent mean ± SEM of three independent experiments. *p=0.0004* for C1 and *p=0.011* for C2 vs. WT determined by an unpaired two-tailed *t-*test. **D**) Plot of fold change in growth over 0 hours and measured every 24hours by MTS assay. Data represent mean ± SEM of three independent experiments, and at least three replicates assayed per experiment. For C1 and C2 vs. WT: *p=0.4368* and *p=0.2146* for 24 hours, *p<0.0001* and *p=0.0008* for 48 hours, and *p=0.0011* and *p=0.0146* for 72 hours respectively, determined by an unpaired two-tailed *t-*test. **D**) O-Propargyl-Puromycin (OPP) incorporation measured in asynchronous cells by normalizing to DAPI. Data represent mean ± SEM and include multiple replicates from three independent experiments. WT vs. C1: *p=0.0001* and WT vs. C2: *p*<0.0001 determined by an unpaired, two-tailed *t-t*est. Molecular weight markers (kDa) denoted on all blots.

**Figure 4.**
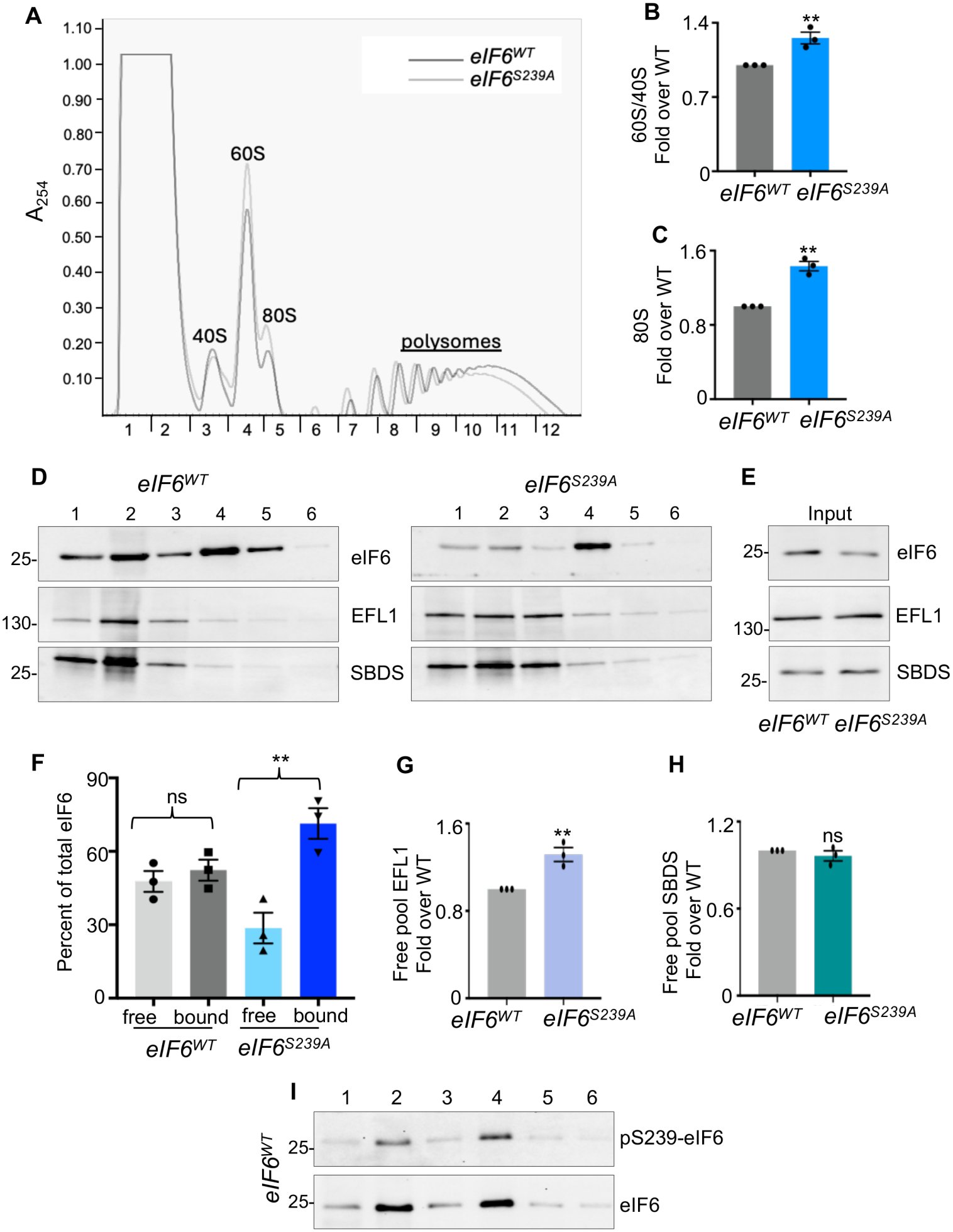
Depletion of free eIF6 pool and altered 60S/40S ratio by loss of S239-phosphorylation in interphase. **A, B and C**) Polysome profile analysis of WT and S239A mutant (C1) in interphase (asynchronous) and quantitation of 60S/40S ratio (**B**) and 80S levels (**C**) as fold over WT. Data represent mean ± SEM of three independent experiments. *p=0.0098* (**B**) and *p=0.0010* (**C**) determined by an unpaired two-tailed *t*-test. **D and E**) Western blot analysis of polysome fractions (1 through 6) represented in A and inputs (**E**) shown. Blots represent three independent experiments. **F**) 60S-bound versus free eIF6 levels in fractions represented in D., quantified and plotted as percent of total eIF6 in all fractions combined. *p=0.9279* (free vs. bound-WT, ns=not significant) and *p=0.0022* (free vs. bound-SA) determined by one-way ANOVA and Tukey’s multiple comparisons test. Data represent mean ± SEM of three independent experiments. **G and H**) Free EFL1 (**G**) and free SBDS (**H**) levels in fractions represented in D., quantified and plotted as fold over WT. Data represent mean ± SEM of three independent experiments. *p=0.0076* (EFL1) and *p=0.3515* (SBDS) determined by an unpaired two-tailed *t*-test. **I**) Western blot analysis of phospho-S239 and total eIF6 in fractions (1 through 6) from polysome profile assay of asynchronous WT cells. Data represent three independent experiments. Molecular weight markers (kDa) denoted on all blots.

An increase in free 60S subunit levels is often observed when late cytoplasmic maturation of the 60S subunit is perturbed, which restricts the release of eIF6^10,20,61^. Therefore, the increase in free 60S levels in the mutant could be due to a higher fraction of eIF6 binding to 60S and sequestering it. Indeed, there was a higher percentage of eIF6 bound to 60S in the mutant, along with a striking decrease in the free pool of eIF6 (non-ribosomal fraction) in the mutant relative to WT (**Figure 4. D, E and F**). Although, the overall levels of eIF6 were modestly lower in the mutant (**Figure 4E**), when we considered the distribution of eIF6 as a percent of total levels, the mutant displayed ∼30% increase in the 60S-bound fraction of eIF6 with a concomitant decrease in the free pool (**Figure 4F**). However, in the WT cells, eIF6 was distributed almost equally between the 60S-bound and free fraction (**Figure 4E**). These results suggest that S239 phosphorylation is important to maintain the free pool of eIF6 and to ensure an equilibrium between the 60S-bound and free fraction. Distribution of the fractions was also verified by probing for RPL23 and RPS3 as markers of the large and small subunit respectively (**Supplementary Figure 4A and B**).

Since there was an increase in eIF6 bound to the 60S subunit, we also assessed the distribution of the eIF6-release factors: SBDS and EFL1-GTPase (**Figure 4. D, E, G and H**). Given the transient nature of their interactions, both SBDS and EFL1 were predominantly observed in the non-ribosomal fraction (**Figure 4D**). No overt changes in the total levels or distribution of SBDS were observed (**Figure 4. D, E and H**). However, there was a modest increase in free EFL1 levels in the mutant, which was not due to changes in total EFL1 (**Figure 4. D, E and G**). These data suggest that the loss of S239 phosphorylation likely hinders the efficient release of eIF6 from 60S by EFL1 and therefore leads to an increase in free EFL1 levels. In addition, eIF6-S239 phosphorylation was observed in both the 60S-bound fraction and free eIF6, suggesting that S239 phosphorylation is not limited to the free fraction (**Figure 4I**).

Given the profound increase in eIF6 phosphorylation during mitosis, the effects of eIF6 phosphorylation on mitotic translation were also determined by using the polysome profile assay (**Figure 5. A, B, C, D and E**). Since global translation is largely repressed in mitosis, a sharp decrease in the polysome peaks for both the WT and mutant mitotic cells relative to interphase was observed along with an increase in the free subunit and monosome levels (**Figure 5A**). However, the polysome peaks were further decreased in the mutant suggesting that mitotic translation is substantially repressed by loss of S239 phosphorylation (**Figure 5A**). The mutant also exhibited a striking decrease in 40S subunit levels with a concomitant decrease in 80S monosome levels (**Figure 5. B, C, and E**). In contrast, the 60S subunit levels were not altered in the mutant (**Figure 5. B and D**). Although the WT cells in mitosis displayed a modest decrease in free eIF6 levels with a concomitant increase in the 60S-bound eIF6 levels, the ratio of 60-bound eIF6 to free eIF6 remained higher in the mutant even in mitosis (**Figure 5. F, G and H**). These findings suggest that S239 phosphorylation is important for maintaining the balance between free eIF6 to 60S-bound eIF6 levels. In addition, both the 60S-bound and free eIF6 was phosphorylated, similar to interphase (**Figure 5I**).

**Figure 5.**
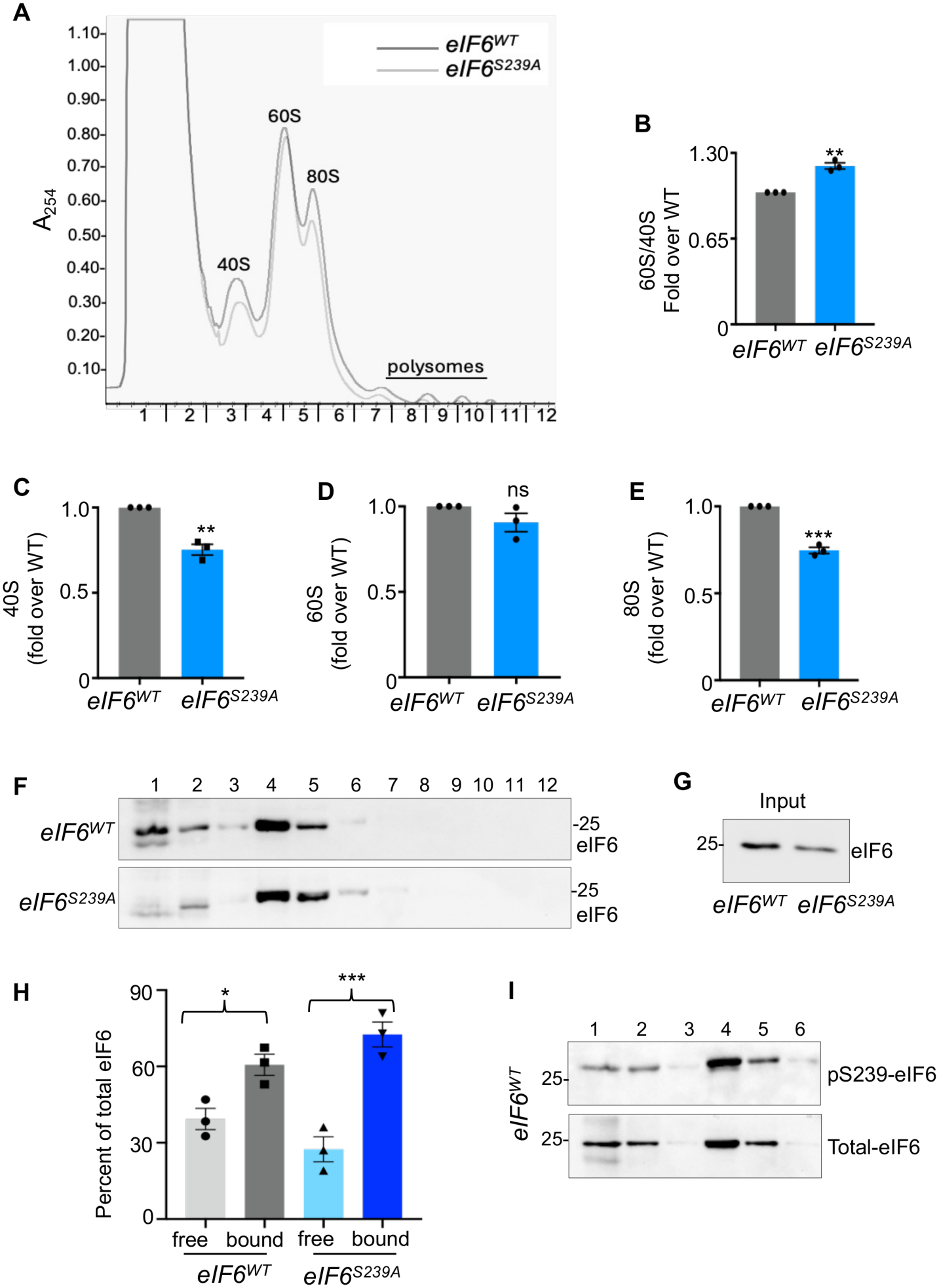
Depletion of free eIF6 pool and marked decrease in 40S and 80S levels by loss of S239 phosphorylation in mitosis. **A, B and C**) Mitotic polysome profile analysis of WT and S239A mutant (C1) and quantitation (**B**) of 60S/40S ratio, (**C**) 40S levels, (**D**) 60S levels, and (**E**) 80S levels. Cells synchronized in mitosis with nocodazole (75ng/ml) for 18hours. Data represent mean ± SEM of three independent experiments. *p=0.0010* (**B**), *p=0.0014* (**C**), and *p=0.157* (**D**), and *p=0.0001* (**E**) determined by an unpaired two-tailed *t*-test. **F and G**) Western blot analysis of polysome fractions (1 through 12) represented in A and input **(G**) shown. Blots represent three independent experiments. **H**) eIF6 levels in 60S-bound versus free fractions quantified using blots represented in F. and plotted as percent of total eIF6 in all fractions combined for WT or mutant. *p=0.0432* (free vs. bound-WT) and *p=0.0005* (free vs. bound-SA) determined by one-way ANOVA and Tukey’s multiple comparisons test. Data represent mean ± SEM of three independent experiments. **I**) Western blot analysis of phospho-S239 and total eIF6 levels in mitotic fractions (1 to 6) represented in A. Data represent three independent experiments. Molecular weight markers (kDa) denoted on all blots.

Defects in 60S biogenesis or maturation, can lead to a compensatory decrease in 40S levels. Therefore, a mitotic proteome analysis was performed to better understand the mode of decrease in 40S levels (**Figure 6, Supplementary Figure 5**). Cells were synchronized in mitosis for a shorter duration in order to capture early events that could regulate 40S levels. Given the variability and limitations of proteomic analysis, we focused on proteins with statistically significant differences rather than a precise fold-change threshold. As expected, a modest but significant decrease in eIF6 levels was observed (**Figure 6A**). Surprisingly, key 40S-assembly factors were also downregulated: NOP14, and NOC4L (**Figure 6. A and B**). NOP14 and NOC4L are part of a nucleolar subcomplex important for the processing of 18S rRNA and pre-40S maturation^62–66^. As part of the small subunit processome in the nucleolus, they are critical for regulating 40S subunit production^62–66^. These results suggest that the decrease in the 40S subunit levels in mitosis is due to an inhibition of 40S assembly.

**Figure 6.**
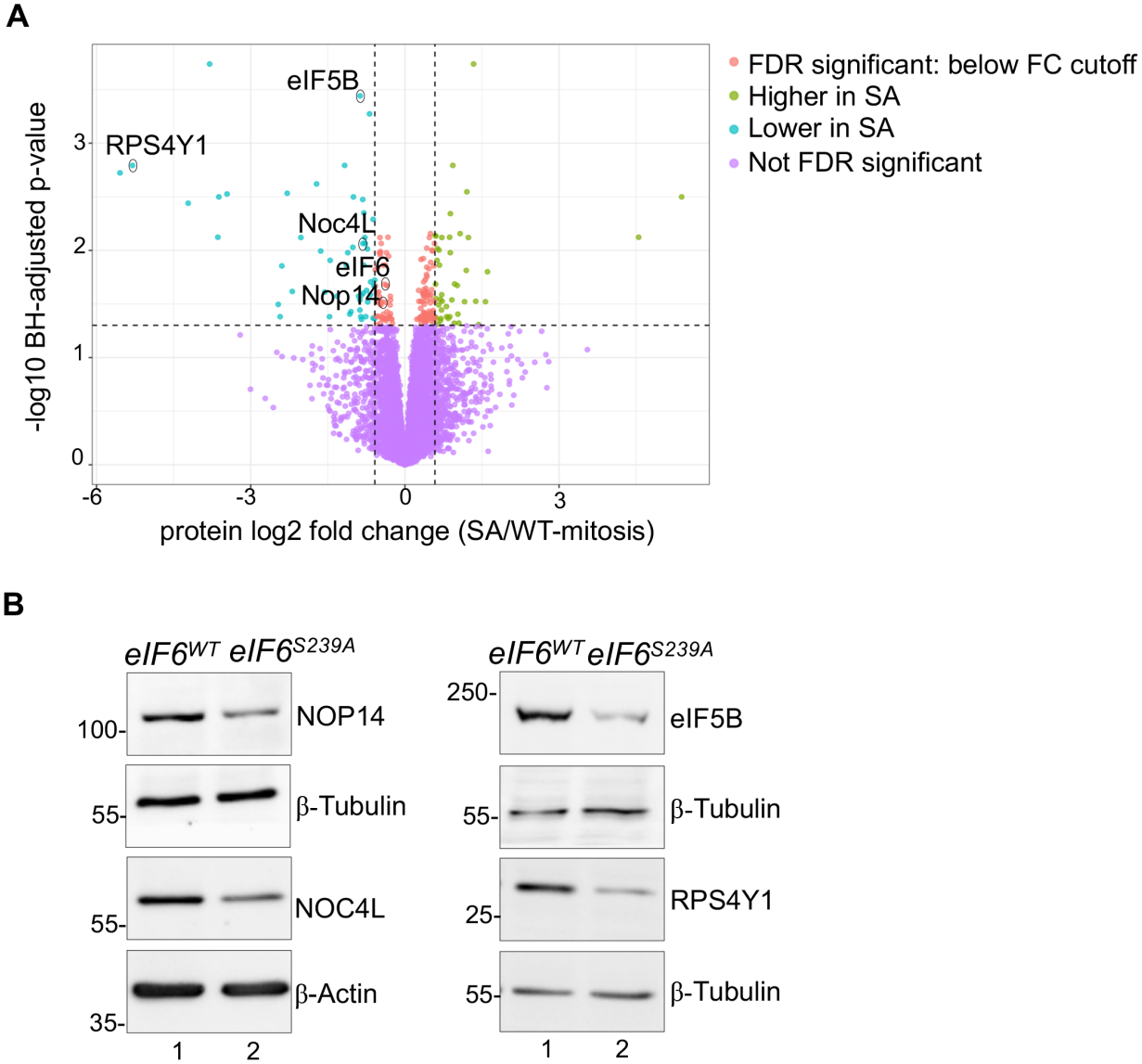
Loss of S239 phosphorylation downregulates 40S-associated factors in mitosis. **A**) Proteomic analysis of cells synchronized in mitosis for a short duration. WT and eIF6-S239A (C1) mutant cells were arrested in G2 with 6µM RO-3306 for 19 hours, released from arrest for 5 min and then synchronized in mitosis with 5µM STLC briefly for 3 hours and collected by shake-off. Samples assayed from three independent experiments. For proteomic analysis, quality control based on the following criteria: high-confidence master proteins; supported by ≥2 unique peptides; and observed abundances in at least two of the three samples in each condition. Differential protein abundance analysis was based on abundances log2-transformed and fitted with a linear model. Differential protein abundance was assessed using limma’s two-sided empirical Bayes–moderated t-tests, with *p* values adjusted using the Benjamini–Hochberg procedure. Adjusted p-values <0.05 used as cut-off as shown by volcano plot. 1.5-fold cut-off used for further analysis of proteins higher or lower in SA relative to WT. **B**) Western blot represents some of the factors downregulated in mitosis, selected based on proteome analysis. Cells were synchronized in mitosis using nocodazole (75ng/ml) for 18 hours. Data represent three independent experiments. β-Tubulin and β-Actin probed as loading control. Molecular weight markers (kDa) denoted on all blots.

A unique feedback regulation was also observed for the 40S-associated factor engaged in subunit joining: eIF5B (**Figure 6. A and B**). eIF5B is functionally opposed to eIF6 and is crucial for the joining of 40S and 60S subunits^67–69^. Through interactions with eIF1A and Met-tRNA_i_^Met^, eIF5B associates with the 48S initiation complex and permits 60S subunit joining. eIF5B also engages in proofreading of the pre-40S assembly by enabling 60S subunit-joining to promote an 80S-like intermediate, which is disassembled to recruit 40S into translation^70,71^. This suggests that in the phosphodead mutant, subunit joining would be impaired both by sequestering 60S by eIF6 and by decreasing eIF5B levels. This profound effect on subunit joining would explain the compensatory decrease in 40S subunit production in the eIF6-S239A mutant cells. In addition, RPS4Y1, the Y-linked isoform 1 of RPS4, a core component of the 40S subunit^72,73^, was markedly reduced in the mutant (**Figure 6. A and B**). RPS4Y1 displayed –5.3 log fold change in mutant relative to WT. The X-linked isoform of RPS4 (RPS4X) was also significantly decreased but displayed –0.24 log fold change relative to WT. The RPS4Y1 isoform is only observed in humans and primates^74^. However, the precise role of RPS4Y1 in 40S function needs to be established.

We further aimed to determine the effect of depleting the free eIF6 pool on sequestering recycled 60S post-termination (**Figure 7A**). A recent study on the eIF6-S235A phosphodead mutant, which targets the S235 phosphosite in the C-terminus of eIF6, revealed a similar alteration in the equilibrium of 60S-bound versus free eIF6^36^. Ribo-Seq analysis of the eIF6-S235A mutant revealed increased stalling of terminating ribosomes^36^. This suggested that depleting the free pools of eIF6 leads to a ribosome-recycling defect in the phosphodead mutant. To further corroborate these effects on ribosome recycling, a secondary analysis of our Ribo-Seq data of the eIF6-N106S mutant ^33^ was performed (**Figure 7B**). The eIF6-N106S mutation that weakens the binding of eIF6 to 60S, would also limit free eIF6 from re-binding efficiently to recycled 60S (**Figure 7A**). Secondary analysis of the Ribo-Seq data revealed an increase in ribosome occupancy in the 3’UTR of many genes for the N106S mutant relative to WT (**Figure 7B**). This increased stalling in the 3’UTR has also been observed for other recycling mutants suggesting a potential slippage of ribosomes into the 3’UTR due to inefficient recycling^75–78^. These results suggest that depleting the free pool of eIF6 by targeting the phosphosites or by inhibiting the binding of eIF6 to recycled 60S, leads to a ribosome recycling defect. Interestingly, the eIF6-N106S mutant that binds weakly to 60S, also showed a decrease in S239 phosphorylation (**Figure 7C**), suggesting that eIF6 binding to the 60S subunit is important for phosphorylation of the S239 site.

**Figure 7.**
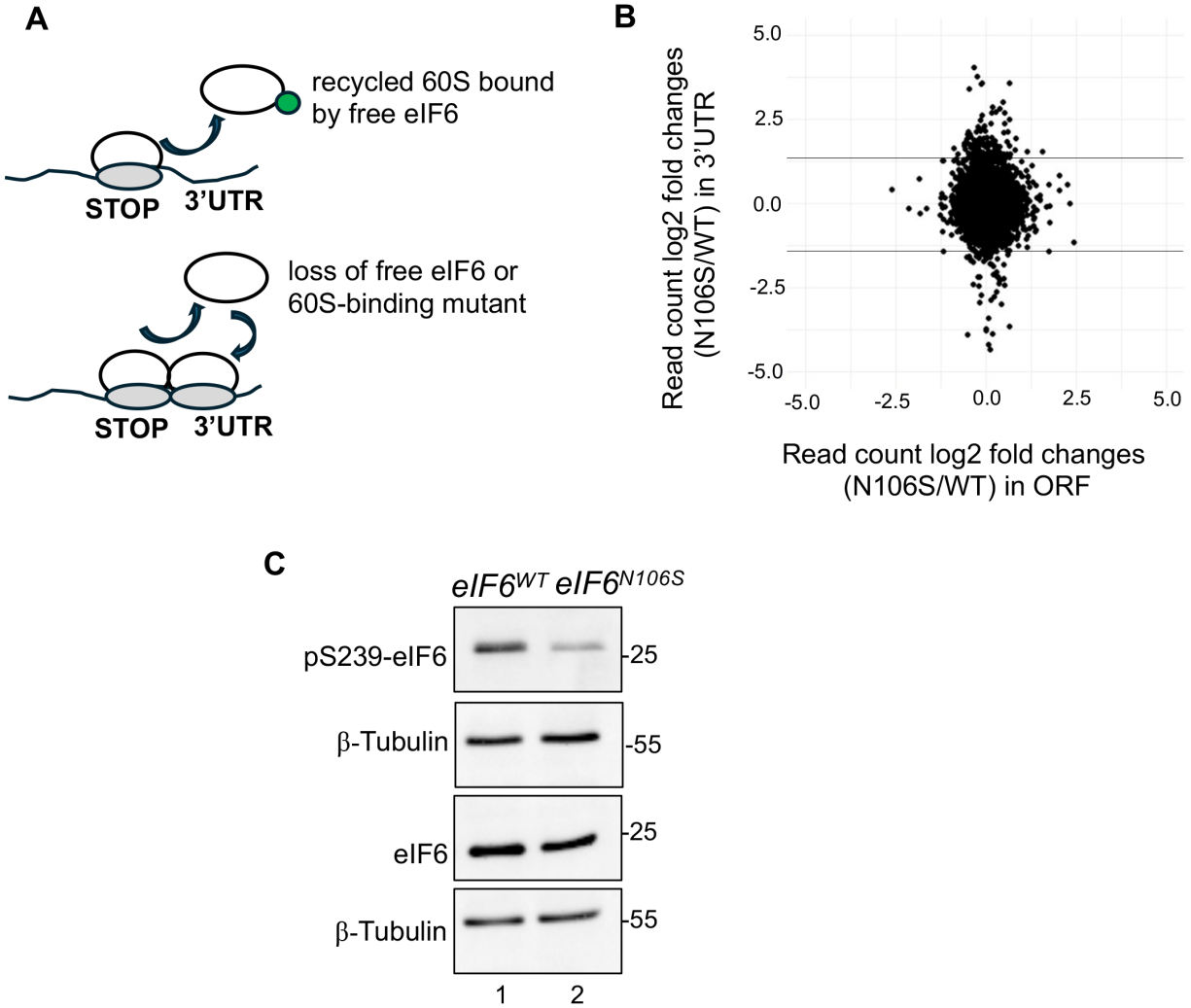
Ribosome occupancy enhanced in the 3’UTR of many genes for the eIF6-N106S mutant relative to WT. **A**) Schematic on top represents the wildtype scenario where 60S subunits released at stop codons are sequestered by free eIF6. Schematic on the bottom represents the scenario wherein weak binding of eIF6 to the recycled 60S as seen for the N106S mutant or loss of free pools of eIF6, is likely to inhibit recycling of 60S leading to ribosome slippage into 3’UTRs as seen for mutants of recycling factors. **B**) Read count log2 fold change 3’UTR versus ORFs between WT and eIF6-N106S mutant determined by Ribo-Seq analysis. More reads on top of the plot indicate increased ribosome occupancy in the 3’UTR of many genes for the eIF6-N106S mutant relative to WT. Genes with at least 10 normalized RPF reads in 3’UTR were used for plot. **C**) Western blot analysis of mitotic pS239-eIF6 levels in eIF6-N106S mutant (homozygous knock-in) clones and isogenic WT. β-Tubulin probed as loading control. Data represent three independent experiments. Synchronization in mitosis using nocodazole (75ng/ml) for 18hours. Molecular weight markers (kDa) denoted on all blots.

Given the importance of eIF6-S239 phosphorylation for mitotic translation, we aimed to determine if loss of phosphorylation resulted in mitotic exit defects similar to the N106S mutant **(Figure 8**). Similar to the N106S mutant, no overt differences in spindle organization or centrosome number were observed for the phosphodead mutant (**Supplementary Figure 6**). However, mutant clones displayed ∼30% increase in binucleate cells suggesting that cytokinesis was disrupted in the mutant cells (**Figure 8. A and C**). Failure to complete cytokinesis gives rise to multinucleated cells that eventually undergo mitotic catastrophe. A marked increase in cells undergoing mitotic catastrophe with giant nuclei or multinuclei and vacuoles were also observed for the mutant clones (**Figure 8. B and D**). These results suggest that S239 phosphorylation of eIF6 is important for the successful completion of cytokinesis.

**Figure 8.**
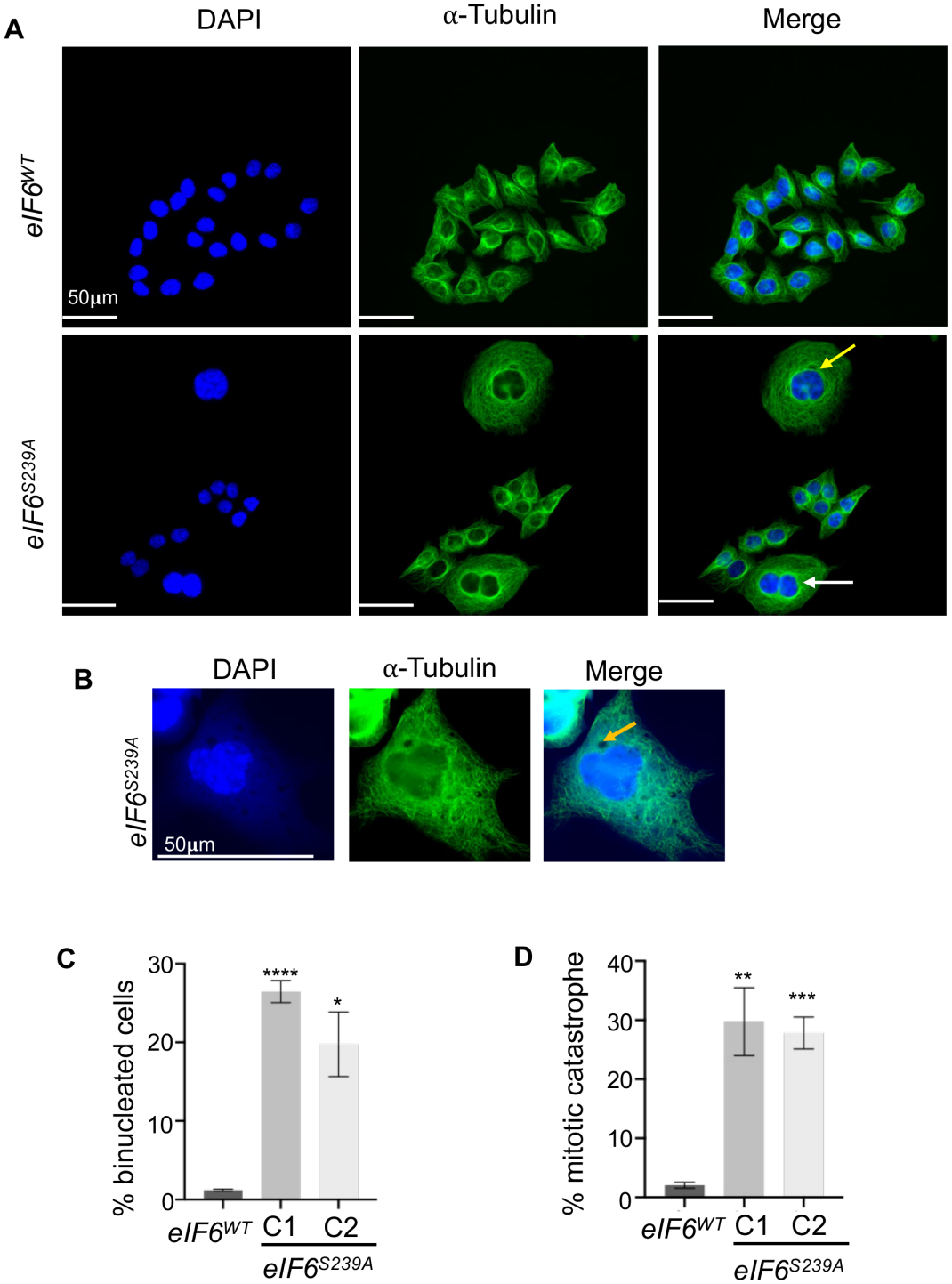
S239 phosphorylation of eIF6 is essential for unperturbed mitotic exit. **A**) Immunofluorescence analysis of asynchronous WT and S239A mutant (C1) showing binucleate cells. (**B**) Mitotic catastrophe in S239A mutant cells indicated by multinucleated cells with vacuoles (orange arrow) and giant nuclei represented in A (yellow arrow). Cells were stained with DAPI (4′,6-diamidino-2-phenylindole, nuclear marker) or probed with anti-β-Tubulin antibody (green) and merged. Scale bar in all images=50µm. **C**) Binucleate cells (white arrow) represented in A. were quantitated for both clones (C1 and C2) and plotted as percent of total cells assayed. At least 100 cells were assayed from three independent experiments. Data represent mean ± SEM. *p<0.0001* (C1 vs. WT) and *p=0.0107* (C2 vs. WT) determined by an unpaired two-tailed *t*-test. **D**) Cells undergoing mitotic catastrophe were quantified and plotted as percent of total cells assayed. At least 100 cells were assayed from three independent experiments. Data represent mean ± SEM. *p=0.0087* (C1 vs. WT) and *p=0.0007* (C2 vs. WT) determined by an unpaired two-tailed *t*-test.

Our previous study identified GSK3 (both α and β isoforms) as the kinase that phosphorylates the S239 site. GSK3 phosphorylates S239 site in a sequential manner with priming at the S243 site, but under the serum-deprived state, when GSK3 is active^37^. However, GSK3 is inactivated by growth factors and insulin in cycling cells by AKT-dependent phosphorylation of GSK3 α and β^79–85^. Therefore, identity of the kinase that phosphorylates eIF6 in cycling cells needs to be determined. eIF6 harbors the canonical RXS/TL motif recognized by the mitotic Aurora-A kinase (**Supplementary Figure 7**). Similar to eIF6 phosphorylation, Aurora-A expression is also cell cycle-coupled. Aurora-A levels are low in the G1 and S phase of cell cycle and increase in the G2 phase with peak expression in mitosis, followed by degradation of Aurora-A as cells exit mitosis^86–88^. Therefore, we aimed to determine if Aurora-A kinase is the cell cycle-specific regulator of eIF6. Indeed, Aurora-A phosphorylated WT-recombinant human eIF6 at the S239 site in an *in vitro* kinase assay (**Figure 9A**).

The S239A mutant incubated with the kinase did not exhibit any phosphorylation, and the phospho-specific antibody did not cross-react with the recombinant eIF6-WT protein, which further highlights the specificity of the phospho-S239 antibody (**Figure 9A**). In addition, a brief treatment (45 min) with the Aurora-A-specific inhibitor (MLN8054), markedly decreased S239 phosphorylation in both mitotic and asynchronous cells (**Figure 9. B and C**). A decrease in pT210-PLK1 phosphorylation, a known substrate of Aurora-A, following MLN8054 treatment confirmed that the inhibitor was effective (**Figure 9B**). These findings establish Aurora-A as the vital kinase that phosphorylates eIF6 at the S239 site in cycling cells.

**Figure 9.**
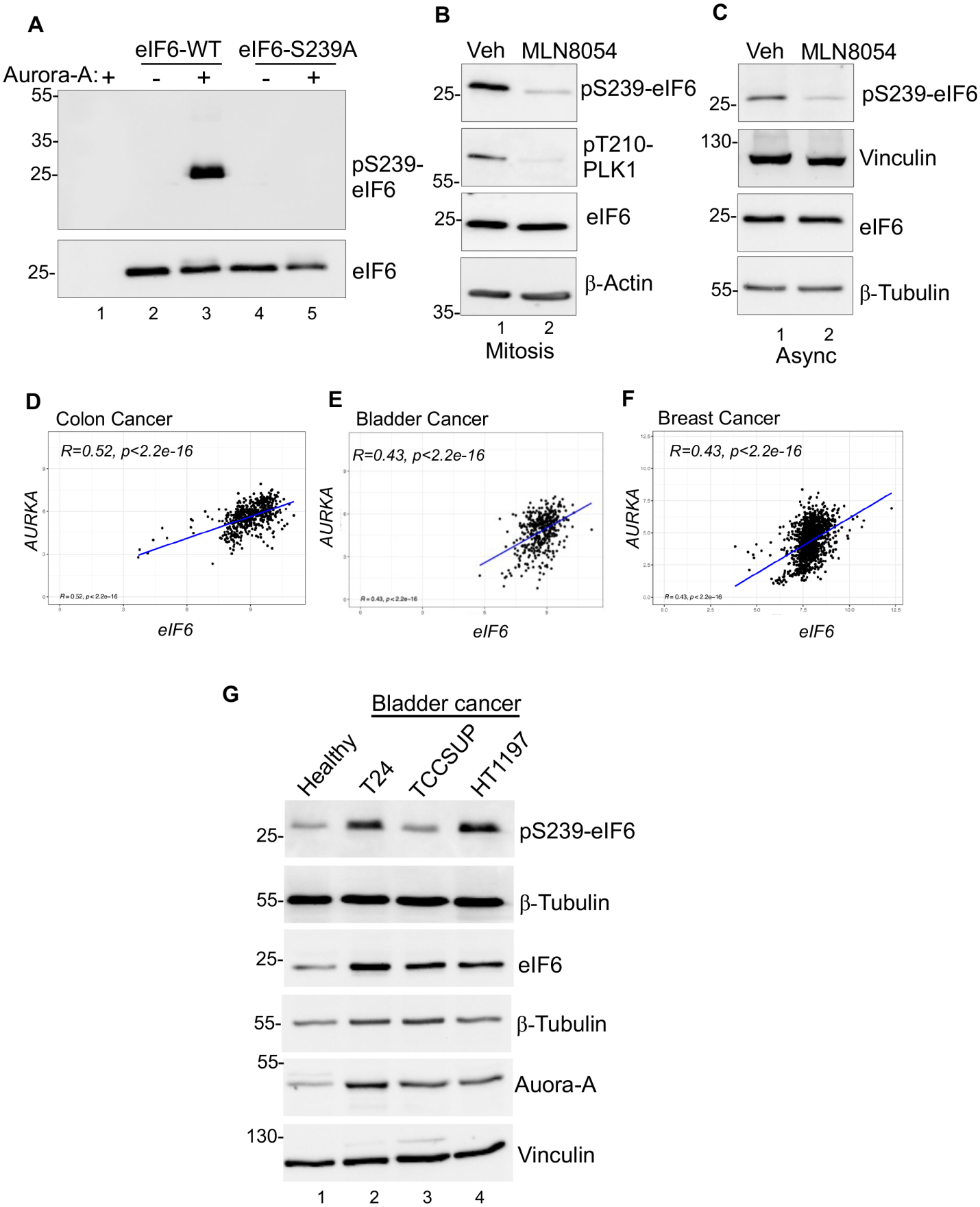
Aurora-A kinase is the cell cycle-specific regulator of eIF6, and S239 phosphorylation is induced in the cancerous state. **A**) Western blot represents *in vitro* kinase assay of Aurora-A kinase (100ng) incubated with recombinant eIF6-WT or eIF6-S239A mutant (750nM) purified from *E.coli*, and reactions incubated at 30℃ for 30 min. Blots probed with the indicated antibodies and represent three independent experiments. **B**) Wild type HCT116 cells synchronized in mitosis with 75ng/ml nocodazole for 18hours, followed by brief incubation (45 min) with 2.5µM MLN8054 (inhibitor of Aurora-A kinase) or vehicle (0.1% DMSO). Mitotic cells were collected by shake-off method. **C**) Asynchronous wild type HCT116 cells were cultured for 24hours followed by brief treatment with 2.5 µM MLN8054 (inhibitor of Aurora Kinase A) or vehicle (0.1% DMSO) for 45 min. Data in B and C. represent three independent experiments. **D, E and F**) Correlation analysis of gene expression of *eIF6* versus *AURKA* in colon cancers (D), bladder cancers (E) and breast cancers (F) based on patient data from TCGA database (The Cancer Genome Atlas, NCI) indicates positive correlation. **G**) Western blot analysis of healthy primary bladder epithelial cells or a small panel of highly invasive bladder cancer cell lines. Blots were probed with the indicated antibodies. β-Tubulin and Vinculin probed as loading controls. Data represent three independent experiments. Molecular weight markers (kDa) denoted on all blots.

Interestingly, both *eIF6* and *AURKA* genes are positioned on the long arm of Chromosome 20 in humans, which is frequently amplified in cancers. Aurora-A is overexpressed in many cancers^86–89^. This suggests that eIF6 and Aurora-A could be co-regulated in cancers. We performed a correlation analysis of *AURKA* and *eIF6* expression in different cancer types: colon, bladder and breast cancers based on the TCGA (The Cancer Genome Atlas, NCI) data (**Figure 9. D, E and F**). *eIF6* and *AURKA* expression were positively correlated in different cancer types (**Figure 9. D, E and F**). We used a small panel of urothelial carcinoma cell lines to assess this correlation. High levels of eIF6 and Aurora-A were positively correlated in the cancer lines tested (**Figure 9G**). eIF6 phosphorylation was also correlated with Aurora-A expression in most cancer cells (**Figure 9G**). However, eIF6 phosphorylation was markedly lower in the healthy (primary) bladder epithelial cells suggesting that eIF6 phosphorylation is at low basal levels in non-cancerous states but is robustly induced in high grade cancers and highly proliferative states (**Figure 9G**).

## Discussion

Here, we show that eIF6-S239 phosphorylation is tightly linked to the cell cycle with low basal levels in interphase that is progressively induced in G2 and mitosis. S239 phosphorylation is restricted to the cytoplasm where both free eIF6 and 60S-bound eIF6 are phosphorylated (**Figure 10**). It is possible that kinases phosphorylate free eIF6 in the cytoplasm, and phosphorylated eIF6 re-binds to the 60S subunit. Alternatively, kinases could phosphorylate eIF6 when bound to the 60S subunit. This scenario is likely as the C-tail of eIF6 is not buried within the eIF6-60S interaction interface and is accessible to kinases. This model is partly corroborated by the decrease in S239 phosphorylation in the N106S mutant, suggesting that binding to the 60S is important for eIF6 phosphorylation. Alternatively, it is possible that the N106S mutation disrupts the interaction of free eIF6 with the kinases, which could also decrease phosphorylation.

**Figure 10.**
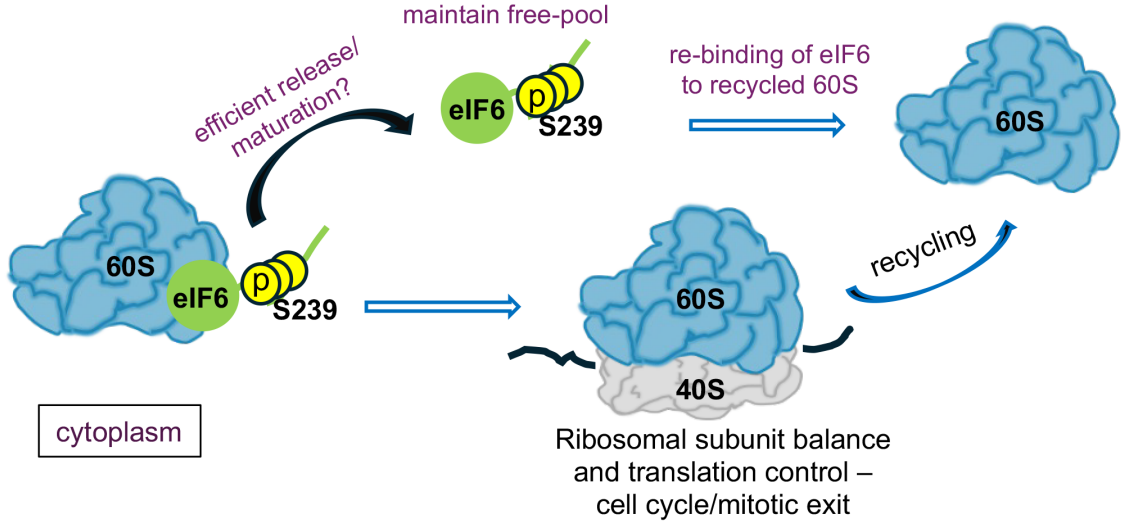
Model depicts the significance of eIF6-S239 phosphorylation for cell cycle progression. Phosphorylation of S239 is restricted to the cytoplasm, wherein both the free and 60-bound eIF6 are phosphorylated in cycling cells. The C-tail of eIF6 exhibits multi-site phosphorylation. Phosphorylation is important for subunit joining either by promoting efficient release of eIF6 by release factors (SBDS and EFL1) or by supporting a late-stage event in 60S maturation. The precise effects of phosphorylation on the release mechanism remain to be explored. S239 phosphorylation is also important to maintain the free pool of eIF6. The levels of free eIF6 and its efficient re-binding to 60S is important for recycling of 60S post-termination. By regulating subunit joining, phosphorylation also preserves subunit stoichiometry. S239 phosphorylation is highly induced in cancerous states and correlates with overexpression of Aurora-A kinase and total eIF6 in cancers. Overall, eIF6-S239 phosphorylation is important for maintaining ribosomal subunit balance and translation control throughout cell cycle, specifically in mitosis, which is crucial for completion of cytokinesis.

The model in **Figure 10**. highlights the importance of S239 phosphorylation in maintaining the balance between 60S-bound and free eIF6 ratios, which in turn regulates free 60S subunit levels. Free 60S levels are increased in the mutant by ∼25% to 30%, which indicates a potential defect in the release of eIF6. Inefficient release of eIF6 could be due to impaired recruitment of the release factor: EFL1, or due to disruption of a late-stage cytoplasmic maturation event that hinders eIF6 release and limits EFL1 association with the 60S subunit.

Since the 60S subunits are not fully sequestered and translation is only partially inhibited in the phosphodead mutant, it suggests that the S239 phosphorylation alone is not sufficient for modulating eIF6 release. There are other phosphosites in the C-tail, and it is plausible that the release mechanism involves a coordinated action of all phosphosites. Lack of phospho-specific antibodies pose a challenge in addressing the synergy with other phosphosites.

The functional outcomes of targeting the S239 phosphosite are similar to targeting the S235 phosphosite. Loss of S235 phosphorylation also resulted in increased binding of eIF6 to the 60S with a decrease in global translation^36^. S235 phosphorylation is also induced by mitogenic signals. These similarities suggest that the two phosphosites could act synergistically to regulate eIF6. However, regulation of S235 and other phosphosites in relation to distinct cell cycle phases is yet to be elucidated.

There is an overall decrease in eIF6 levels in the S239A-phosphodead mutant. Lower levels of eIF6, especially a depletion of free eIF6 could result in inefficient splitting of ribosomal subunits leading to an increase in empty 80S levels, as observed during interphase. A reduction in total eIF6 levels was also observed previously when we targeted all four phosphosites in the C-tail^37^. How total eIF6 levels are decreased due to mutations in the C-tail remains unclear. Preliminary data indicate that treatment with the proteasome inhibitors could not rescue the levels of mutant eIF6 suggesting that the reduction in eIF6 levels could be due to proteolytic degradation or due to a feedback response to ribosomal stress leading to decreased transcription of eIF6.

Loss of free eIF6 or poor binding of eIF6 to the 60S subunit (N106S mutant) would also affect re-binding of eIF6 to the recycled 60S subunits (**Figure 10**). A direct involvement of eIF6 in ribosome recycling was shown previously in *in vitro* studies, wherein the efficiency of dissociating the 40S and 60S subunits into post-termination complexes by the recycling factor-ABCE1, was markedly increased with the addition of eIF6 to sequester the recycled 60S subunits^90^. Similar defects in recycling with stalling in the 3’UTR is also observed for mutants of rescue and recycling factors such as Dom34 in yeast (Pelota in humans) and ABCE1, suggesting a slippage of ribosomes into the 3’UTR when the efficiency of recycling is perturbed^76,77^. Interestingly, loss of Pelota in mouse embryos also impairs mitotic progression and results in aneuploidy, although the cause of this mitotic instability is undetermined^91^.

Perturbations in 60S subunit biogenesis or maturation are often compensated by a reciprocal decrease in 40S levels due to an inhibition of 40S assembly or degradation. Mitotic proteome analysis revealed a unique feedback mechanism in the mutant wherein the assembly of 40S is downregulated by limiting the production of the NOP14/NOC4L complex and eIF5B. The mechanisms that communicate the defects in 60S assembly to the 40S assembly factors are intriguing and remain to be explored, specifically in mitosis. Although, there is increased binding of eIF6 to 60S and global translation repression throughout interphase and mitosis in the phosphodead mutant, the acute effects on 40S levels are only observed in mitosis. It is likely that ribosome synthesis in interphase compensates for any 40S assembly defects in interphase. However, since ribosome synthesis is inhibited in mitosis and with prolonged synchronization in mitosis, impaired 40S assembly results in lower 40S levels.

It remains to be determined as to why S239 phosphorylation needs to be enhanced in mitosis. This unique role of phosphorylation in mitosis could be to ensure ribosomal subunit balance during mitosis, especially in mammalian cells when the nuclear envelope barrier is broken and when the levels of free ribosomal subunits are enhanced due to translation inhibition. It also remains unclear as to why altered ribosomal subunit stoichiometry affects cytokinesis much more than other events in mitosis. Similar failures in cytokinesis have been observed when 60S assembly and mitotic translation is inhibited, which was also observed for the N106S mutant^33,46,91,92^. Mitotic defects were more severe for the N106S mutant, which also exhibited modest chromosome segregation defects unlike the S239A mutant^33^.

The N106S mutation also affected S239 phosphorylation suggesting that the functional outcomes of targeting eIF6 and 60S interactions could be partly coupled to its effects on phosphorylation. Since the extent of phosphorylation varies between cell types, it could also explain some of functional differences that were observed with the N106S mutation between normal and cancerous cells, and across species^17,33,93^. In yeast, the N106S mutation rescued the translational and growth defects of *Sdo1* (SBDS) deleted cells^17^. We also determined if the N106S mutation could rescue the growth of yeast cells depleted of *TIF6 (eIF6*) using an inducible system. As shown in **Supplementary Figure 8**, exogenous expression of the N106S and Y151A (another interaction site-mutant) were able to rescue the slow growth of the Tif6 depleted cells, which is distinct from its effects in some mammalian cell types. However, N106S is overexpressed in this context and could compensate for the weak interactions between eIF6 and 60S. It remains to be determined if Tif6 in yeast is phosphorylated.

Another unique aspect of the S239 phosphosite is the engagement of different kinases based on the physiological context. Aurora-A kinase phosphorylates S239 during cell cycle progression and GSK3 phosphorylates the S239 site and adjacent phosphosites in the C-tail under serum starvation conditions^37^. Given the functional relevance of phosphorylation in maintaining basal translation rates and eIF6 subcellular distribution during cell cycle progression and during starvation conditions, it is conceivable that S239 phosphorylation has to be preserved under different states. This has been observed for other factors such as eIF2α where S51 is phosphorylated by four different kinases based on the stress response or Replication Protein A (RPA), a DNA-repair factor, where the same sites are phosphorylated by more than one kinase depending on the context of genomic stress^94^.

The positive correlation between Aurora-A kinase and eIF6 overexpression in different types of cancers is striking. It remains to be determined as to how overexpression of Aurora-A kinase could lead to overexpression of eIF6. In general, we do not have a clear understanding of the signaling mechanisms that lead to overexpression of eIF6 in cancers. We previously showed that eIF6 is upregulated in high-grade invasive cancers much than low-grade cancers^33^.

Overexpression of eIF6 inhibits translation in normal cells due to altered ribosomal stoichiometry^23^. Therefore, overexpression of eIF6 in cancers has to be coordinated with ribosome biogenesis and ribosome levels to promote cancer growth. In support of this model, we observed a positive correlation between eIF6 expression and high levels of ribosomal proteins in different cancer types (**Supplementary Figure 9**), suggesting that any increase in ribosome biogenesis has to be aligned with a concomitant increase in eIF6 to maintain ribosomal subunit balance. Future studies will decipher the interplay of eIF6 and ribosome biogenesis in cancers.

## Acknowledgements

We thank Dr. Miao Yong at the Genome Engineering and IPSC Center, and GESC@MGI at Washington University in St. Louis for their technical support. We also thank Dr. Grzegorz Sabat (University of Wisconsin Madison-Mass Spectrometry Core) for proteome analysis.

## Funding and Additional Information

This work was supported through grants from the National Institutes of Health, NIGMS R01GM143179 (S.O.), NSF1951332 (Z.L.), R15GM154275 (Y.W.), SURGE-SLU award (L.Z.), R01CA276308, R01CA311423, R01CA317052, DOD PRCRP – CA220034, American Cancer Society and Bladder Cancer Advocacy Network (A.H).

## Data Availability

All data have been included in the manuscript.

## Author Contributions

Conceptualization: SO; experimental design: SO; methodology & experiments: PR, SA, AK, JK, SU, YW, LZ, SA, AH and SO; bioinformatics: ZL; project administration and supervision: SO; writing: SO; writing methods: PR, SA, ZL, and YW; writing, review and editing: all authors.

## Methods

### Cell culture and reagents

All cell lines used in this study were purchased from American Type Culture Collection (ATCC). The human colorectal carcinoma cell line (HCT116) was cultured in McCoy’s 5A (modified) medium with 10% fetal bovine serum (FBS) and 100 units/ml penicillin and 100 mg/ml streptomycin (Penn/Strep) (Gibco). HEK293 and HEK293T cell lines were cultured in Dulbecco’s modified Eagle’s medium (DMEM) with 10% FBS and Penn/Strep. The human bladder cancer cell lines: HT1197 and TCCSUP were cultured in EMEM media with 10% FBS and Penn/Strep, T-24 cell line was cultured in McCoy’s 5A medium with 10% FBS, and Penn/Strep and primary bladder epithelial (A/T/N): normal human (BdEC) cells were cultured in bladder epithelial cell basal media (ATCC) supplemented with bladder epithelial growth factor kit (ATCC). Cell lines are routinely tested for the absence of mycoplasma contamination. To induce oxidative stress, 1 x 10^6^ cells were seeded per 100mm dish and cultured for 44 h, followed by treatment with 4mM H_2_O_2_ for 1 h. For serum starvation studies, 1.2 x 10^6^ HCT116 cells and 1.8 x 10^6^ HEK293 cells were seeded on 100mm dishes and cultured in media with 10% FBS overnight. Next day, cells were washed twice with sterile 1X PBS and starved in media with 0.1% FBS for 24 h.

### CRISPR/Cas9 gene editing

Homozygous eIF6-S239A knock-in mutants were generated by the Genome Engineering & Stem Cell Center (GESC@MGI) at Washington University in St. Louis. The S239A point mutation was introduced by transfecting HCT116 cells with synthetic gRNA (5’-AATGAGGGAATCCCGCATGC<u>NGG</u>) and Cas9 complex along with donor single-stranded oligonucleotides, ssODN A: gtcagtggtggagagtgtcttcaagctgaatgaagcccagcctagcaccattgccaccag TatgcgAgatGccctcattgacaggtacctggggcctctcctttcttctgctcagggttgggggttaactt, ssODN B: gtcagtggtggagagtgtcttcaagctgaatgaagcccagcctagcaccattgccaccTCcatgcgTgatGccctcatt gacaggtacctggggcctctcctttcttctgctcagggttgggggttaactt. Synthetic gRNAs and ssODNs were obtained from IDT. Homozygous knock-in mutants were screened using Next-Generation sequencing and positive clones were confirmed through genotyping before cryopreservation. Positive clones were expanded and cryopreserved. Clones were negative for mycoplasma and authenticated by STR profiling (GESC@MGI). Clones were not cultured beyond 5 passages.

### Western blotting

Cells were lysed in mammalian cell lysis buffer (MCLB) [50mM Tris–HCl pH 8.0, 5mM ethylenediaminetetraacetic acid (EDTA), 0.5% IGEPAL CA-630, 150mM NaCl] supplemented with the following inhibitors prior to lysis: 1mM phenyl methyl sulfonyl fluoride (PMSF), 1mM sodium fluoride, 10mM β-glycerophosphate, 1mM sodium vanadate, 2mM Dithiothreitol (DTT), 1X protease inhibitor cocktail (Sigma-Aldrich) and 1X phosphatase inhibitor cocktail (Santa Cruz Biotechnology). Lysates were rocked for 15 min at 4°C and clarified by centrifugation at 14,000 rpm for 10 min at 4°C. Proteins were resolved by sodium dodecyl sulfate–polyacrylamide gel electrophoresis (SDS-PAGE) and transferred onto nitrocellulose membrane (0.45μm; Bio-Rad Laboratories). Please note that for the comparison of total eIF6 levels in WT versus mutant, given its abundant endogenous levels in this cell type, not more than 10 μg to 20μg total protein per sample was assayed by SDS-PAGE. Membranes were blocked for 1 h at room temperature (RT) in 5% nonfat dry milk dissolved in tris buffered saline with 0.1% Tween 20 (TBS-T). Detailed information on the primary antibodies used in this study is included in **Supplementary Table1**. The phospho-specific S239 antibody was custom-generated using a C-terminal phosphopeptide by Genscript. Membranes were probed with horseradish peroxidase-conjugated secondary antibodies at 1:30,000 dilution (Jackson Immuno-research) in TBS-T buffer. Blots were developed with enhanced chemiluminescence (ECL) substrate (Pierce). Images were captured using iBright CL1500 imager and blots were quantified using iBright analysis software (Thermo Fisher Scientific).

### Cell synchronization

To synchronize cells in prometaphase, 1.5 x 10^6^ cells were seeded per 100mm dish, and cells grown to 50% to 60% confluency were treated with 75ng/mL nocodazole for 18 h or 5μM S-trityl cysteine (STLC) (Sigma-Aldrich) for 19 h. Mitotic cells were collected by the shake-off method where plates were gently tapped to collect the rounded miotic cells that dislodge easily. Cells were centrifuged at 2,000 rpm for 4 min at 4°C. Cell pellets were washed twice with cold 1X Phosphate Buffered Saline (1X PBS) and lysed in MCLB buffer as described above for western blot analysis. To assess cells in early G1 phase, mitotic cells collected by the shake-off method were washed twice with sterile 1X PBS and cultured in fresh media for 3 h. For G1/S synchronization using the double thymidine block, 1 x 10^6^ HCT116 cells were seeded per 100mm dish and cultured overnight. Next day, cells were treated with 2mM thymidine (Sigma-Aldrich) for 16 h and released from the first thymidine block by washing twice with sterile 1X PBS and cultured in fresh media for 8 h. Cells were synchronized again using 2mM thymidine for 16 h, and cells synchronized at the G1/S boundary were harvested prior to release. To assess cells in the S and G2 phases, cells were released from the second thymidine block by washing twice with 1X PBS and cultured in fresh media for 3 h (S phase) and 6 h (G2 phase) post-release. To synchronize cells in late G2, 1.5 x 10^6^ HCT116 cells were seeded per 100mm dish and treated with 6μM RO-3306 inhibitor for 19 h. Cells were released from G2 arrest by washing twice with 1X PBS and cultured in media for 45 min to permit mitotic progression. Since these rounded mitotic cells do not dislodge easily, they were collected using a cell scraper along with other cells adhered to the dish. To fully synchronize cells in mitosis, cells were released from RO-3306 arrest by washing twice with 1X PBS and cultured in fresh media for 5 min, followed by short-term treatment with low-dose nocodazole (50 ng/ml) for 3 h, and mitotic cells were collected by the shake-off method.

### Subcellular fractionation

Subcellular fractionation was performed as described previously^33^. 700,000 HCT116 cells were cultured per 100mm dish for 40 hours. To assay for total protein input, cells were lysed in MCLB buffer supplemented with inhibitors as described above. To extract the cytoplasmic fraction, cells were lysed in 300 µL (two dishes pooled per sample) of cell lysis buffer (10mM HEPES, pH 7.5, 10mM KCl, 0.1mM EDTA, 0.5% IGEPAL) supplemented with the following inhibitors: 10 mM β-glycerophosphate, 1mM sodium vanadate, 2mM DTT, 1X protease inhibitor cocktail (Sigma–Aldrich), 1X phosphatase inhibitor cocktail (Santa Cruz Biotechnology), and 0.5mM PMSF. For cytoplasmic fractionation, lysates were incubated on ice for 15 min with intermittent gentle mixing by inverting the tube and vortexing on high for 10 sec. Cells were centrifuged at 12,000xg for 10 min at 4°C, and the cytoplasmic supernatant was collected. For nuclear extraction, nuclear pellets were gently washed four times in cell lysis buffer and centrifuged at 3,000 rpm for 5 min at 4°C. Nuclear pellets were re-suspended in 75 μL of nuclear extract buffer (20mM HEPES, pH 7.5, 400mM sodium chloride, 1mM EDTA) supplemented with the following inhibitors: 10mM β-glycerophosphate, 1mM sodium vanadate, 2mM DTT, 1X protease inhibitor cocktail (Sigma–Aldrich), 1X phosphatase inhibitor cocktail (Santa Cruz Biotechnology), and 0.5mM PMSF. Nuclear pellets were solubilized on ice for 30 min by vortexing on high for 15 sec, every 10 min followed by centrifugation at 12,000 xg for 15 min at 4 °C. Both nuclear and cytoplasmic fractions were analyzed by western blotting.

### Cell viability and Click-iT translation assay

Cell proliferation rate was measured using Cell Titer 96 Aqueous One Solution Cell Proliferation (MTS) assay (Promega). 5,000 cells per genotype in phenol red-free McCoy’s media were cultured on a 96-well plate. To each well, 20μl of MTS reagent was added and incubated at 37 °C for 1 h. Absorbances were measured at 495 nm (Synergy H1-BioTek). The rate of cell proliferation at each time point was calculated as fold change in final absorbance over initial (0 h) absorbance of the respective wells. Background absorbances of control wells with media only were subtracted from other absorbances. Global translation rates were determined using *Click-iT* OPP (O-propargyl-puromycin) Alexa Fluor 488 Protein Synthesis HCS Assay Kit (Invitrogen). Briefly, 3,000 cells were cultured in 96-well plates for 44h and incubated with Click-iT OPP reagent (20μM) for 30 min at 37°C. The cells were washed with 1X PBS and fixed in 4% PFA for 1 h. Cells were then incubated with Alexa Fluor 488 picolyl azide for 30 min at RT. To determine cell number, the nuclei in each well were stained with HCS nuclear mask blue dye for 30 min at RT. Fluorescence was recorded using plate reader (Synergy H1-BioTek) and fluorescence intensity of AF488 was normalized to nuclear fluorescence intensity. OPP incorporation rates were normalized to 0.1% DMSO vehicle control.

### Polysome profile analysis

Polysome profile analysis was performed as described previously^33^. For polysome profiling of cells in interphase (asynchronous cells), 1.2 x 10^6^ eIF6-WT cells and 1.3 x 10^6^ eIF6-S239A mutant cells were cultured per 100 mm dish to match cell densities. ∼40h later, cells at ∼75% density, were treated with 100 μg/ml cycloheximide (Tocris) for 5 min at 37°C, followed by washing twice with ice-cold 1X PBS buffer supplemented with 100μg/ml cycloheximide. Cells were lysed in 1X polysome lysis buffer [50 mM HEPES pH 7.4, 250 mM KCl, 5mM MgCl_2_, 250mM sucrose, 1% Triton X-100, 1% sodium deoxycholate, 100μg/ml cycloheximide, 100 units/ml Superasin (Invitrogen), 0.25X protease inhibitor cocktail EDTA free (Roche, Sigma), 1X Halt phosphatase inhibitor cocktail EDTA free (Thermo Scientific)], rocked at 4°C for 10 min and centrifuged at 13,000 rpm for 10 min. Samples with the same OD units (∼8 OD) measured at 260 nm absorbance were loaded per linear sucrose gradient (20–47%). Sucrose gradients were prepared using: 20mM HEPES pH 7.4, 200mM KCl, 10mM MgCl2, 100μg/ml cycloheximide, RNase-free sucrose, and layered manually, flash frozen in liquid N_2_ and thawed overnight at 4°C before use. For comparison of eIF6-WT versus eIF6-S239A, the same OD units of lysate in the same volume (700μL) were layered on top of sucrose gradients, and gradients were centrifuged at 35,000 rpm for 3h using a SW41Ti rotor (Beckman Coulter) with deceleration setting 9. Fractions were collected every 30 sec (1.5 ml/min flow rate) using Brandel fractionation system and absorbance recorded at 254 nm. The relative area under the curve (AUC) was calculated using the Peak Chart software (Brandel). For polysome profiling of mitotic cells, 1.8 x 10^6^ cells for eIF6-WT and 2 x 10^6^ cells for eIF6-S239A mutant were cultured per 100mm dish overnight, and next day, cells were synchronized in mitosis using STLC (5μM) for 19 h. Cells were treated with 100μg/ml cycloheximide (Tocris) for 5 min at 37°C and mitotic cells were collected using the shake-off method, followed by centrifugation. Cell pellets were washed twice with ice-cold 1X PBS supplemented with 100 μg/ml cycloheximide and lysed in 1X polysome lysis buffer as described above.

#### TCA precipitation

For precipitation of sucrose gradient fractions with trichloroacetic acid (TCA), 105μl of 3M TCA was added per 750μl fraction and vortexed at high speed for 20 sec and precipitated overnight at –80°C. Samples were thawed at RT for 30 min and centrifuged at 14,700 rpm for 35 min at 4°C. Supernatant was discarded and pellet was washed using 1ml of acetone and centrifuged again at 14,700 rpm for 35 min at 4°C. Supernatant was discarded and pellet was air dried for 20 min at RT and resuspended in 1X Laemmli (SDS) buffer diluted in 1X PBS. The acidic samples (yellow) samples were neutralized by adding 5μl of 1M Tris. To keep volumes consistent across the samples, an equal volume of 1M Tris was added to rest of the fractions. Samples were denatured by boiling for 8 min and same volume of each fraction was assayed by western blot analysis.

### Proteomics

For proteome analysis, 1.5 x 10^6^ cells were cultured per 100 mm dish and at 50%-60% confluency, cells were treated with 6μM RO-3306 inhibitor for 19 h. Cells were washed twice with 1X PBS and released from G2 arrest by culturing in fresh media for 5 min, followed by mitotic arrest using STLC (5μM) for 3 h. Mitotic cells were collected by the shake-off method and cell pellets were washed with cold 1X PBS, flash-frozen in liquid N_2_. WT and eIF6-S239A mutant mitotic cells were collected from three independent experiments.

#### Enzymatic digestion and SPE clean up

Proteome analysis was performed at the University of Wisconsin Madison mass spectrometry core. Cells were stored in –80°C until lysis. Magnetic Proteomics Sample Prep (MPSP) Kit from Promega was used for subsequent SP3-based sample preparation according to the manufacturer protocol where 200µl of whole cell lysis solution was added to the cells along with 4µl of 500mM DTT [10mM final] and samples were sonicated with a sonication probe set to 3W twice for 15 sec with rest on ice in between. Subsequently samples were incubated at 78°C for 10 min, cooled to room temperature and 10µl of 550mM CAA [25mM final] was added for cysteine carbamidomethylation at RT for 15 min. Finally, 50µl of magnetic beads [1mg] and 1,000µl of acetonitrile [79% final] was added and samples were incubated in a thermomixer set at 24°C and shake at 1,200rpm for 30 min. Following manual defined set of washing steps final digestion was set up with 175µl of digestion buffer with 25μl of 100ng/μL Trypsin/LysC mix solution (Promega Corp) with o/n incubation at 40°C with shaking at 1,200rpm. Subsequently supernatant was removed and acidified with 10µl of 2.5% TFA [0.5% final]. Samples were desalted and concentrated using Pierce™ C18 SPE pipette tips (100µl volume) per manufacturer protocol. Eluates in 70%:30%:0.1% acetonitrile: water: TFA acid (vol: vol) were dried to completion in the speed-vac and finally reconstituted in 80μl of 0.1% formic acid and 2% acetonitrile for injection on the instrument.

#### NanoLC-MS/MS

Peptides were analyzed on Orbitrap Astral Zoom™ platform (ThermoFisher Scientific), where 1µl of each sample was injected using Vanquish™ Neo UHPLC delivery system (ThermoFisher Scientific) equipped with an EASY-Spray™ electrospray source (held at constant 50°C). Chromatography of peptides prior to mass spectral analysis was accomplished using capillary emitter column (PepMap™ Neo C18, 2µM, 100Å, 500 x 0.075mm, Thermo Fisher Scientific). NanoHPLC system delivered solvents A: 0.1% (v/v) formic acid, and B: 80% (v/v) acetonitrile, 0.1% (v/v) formic acid at 0.60µL/min to load the peptides at 1% (v/v) B followed by rapid 0.1 min ramp to 5%B and analytical gradient from 5% (v/v) B to 30% (v/v) B over 33.4 min when it concluded with rapid 3 min ramp to 62.5% (v/v) B and a 3.5 min flash-out at 99% B. As peptides eluted from the HPLC-column/electrospray source survey MS scans from 380 to 980 m/z were acquired in the Orbitrap with a resolution of 240,000, max inject time of 5ms, AGC target of 5,000,000 and RF Lens (%) at 40 followed by 300 scan events of segmented DIA acquisition with window placement optimization ON, HCD-type MS2 25% collision energy fragmentation into Astral detector with 2 m/z isolation window in the quadrupole with max inject time of 3ms, AGC target of 50,000 with allowed pre-accumulation and total 0.6 second cycle time.

#### Data analysis

Raw data was directly imported into Proteome Discoverer 3.3.1.110 where protein identifications and quantitative reporting was generated. Chimerys search engine with Inferys 5.8 fragmentation prediction model were used for identifications with MS2 Apex fragment ion used for quantification to interrogate *Homo sapiens* (human) reference proteome database (UP000005640, 09/16/2026 download, 20,578 total entries) along with common lab contaminants cRAP database (116 entries). Chimerys settings required full enzyme specificity with Trypsin/P selectivity, peptide length 7-30, charge 1-6, data completeness mode ON and candidate scoring set to balanced. Fragment mass tolerance was set at 10ppm before Chimerys re-calibration. Cysteine carbamidomethylation were selected as static modifications whereas methionine oxidation was selected as variable modification. Peptide and protein identifications were based on q-values and only accepted under strict 1% FDR cut offs. For the total protein quantification processing Fragment Ion Quantifier settings were used on unique peptides. Protein grouping was considered for uniqueness and protein abundance calculations were based on summed abundances. Normalization was executed on total sum of peptide amount intensity values. T-test (background based) hypothesis testing was executed without imputation mode being executed and protein ratios were calculated based on pairwise ratios where median of all possible pairwise peptide ratios were calculated between replicates of all connected peptides. Additional details on proteome analysis and statistical methods are provided in the figure legends.

### Immunofluorescence

Immunofluorescence analysis was performed as described previously^33,95^. Briefly, 3 to 4 x10^4^ HCT116 cells were seeded on poly-D-lysine coated glass coverslips (Neuvitro) in a 12-well plate for 48 h. The cells were washed with 1X PBS and fixed in 4% PFA overnight at 4°C. Next day, cells were permeabilized with 2% Triton X-100 diluted in 1X PBS for 15 min and blocked using 2% bovine serum albumin (BSA) resuspended in 1X PBS with 0.1% IGEPAL for 30 min at RT. Cells were incubated with α-tubulin (1:45; Cell Signaling) antibody diluted in blocking buffer for 1h at RT. Coverslips were rinsed thrice in wash buffer (1X PBS, 0.1% IGEPAL) and then incubated for 45 min with donkey anti-rabbit Alexa Fluor 546 (1:500) (Thermo Fisher Scientific). Coverslips were rinsed four times in wash buffer, followed by mounting on frosted microscope slides (Fisher) using ProLong Gold antifade reagent with DAPI (Invitrogen). Immunofluorescence was imaged using Leica DM6 B upright microscope with a 100X oil immersion objective. Digital images were captured using Leica DFC 9000GT camera and processed by LAS X imaging software. Look-up table (LUT) is linear and covers the full data range.

### Purification of recombinant full-length human eIF6

Recombinant full-length human eIF6 with 6X-His tag at the N-terminus was purified as described before^42^ except Origami B(DE3) competent cells (Sigma-Aldrich) were used. pETDuet-1-eIF6-WT or S239A plasmid (Genscript) and the pTf16 (Takara Biosciences) plasmid to express the Trigger Factor chaperone was co-transformed into Origami B(DE3) cells. Bacterial cultures were grown at 37°C in LB media supplemented with 15μg/ml Kanamycin, 34μg/ml Chloramphenicol, 75μg/ml Ampicillin, 12. μg/ml Tetracycline and 2mg/ml L-arabinose (to induce chaperone expression). When cultures reached OD_600_ of 0.4 to 0.5, cells were induced with 0.4mM IPTG and shaken at 250 rpm for 20 h at 20°C. Cells were resuspended in lysis buffer (50mM Tris–HCl pH 8.0, 300mM NaCl, 10mM imidazole, 1 mM TCEP, 1 mM PMSF and 10% Glycerol). The subsequent purification steps were performed as described before^42^.

### *In vitro* kinase assay and inhibitor treatment

For *in vitro* kinase assay, 750nM of human eIF6-WT or eIF6-S239A recombinant protein was incubated with 1µl Aurora-A kinase (0.1 µg/µl) (Cat# V1931, Promega) in kinase reaction buffer (50 mM Tris-Cl pH 7.5, 10 mM MgCl2, 2 mM DTT, 0.8 mM ATP) at 30°C for 30 min. For Aurora-A kinase inhibitor treatment, HCT116 eIF6-WT cells were synchronized in mitosis with nocodazole 75ng/ml for 18 h, followed by incubation with 2.5μM MLN8054 inhibitor (Selleck) or 0.1% DMSO (vehicle) for 45 min, and assayed by western blotting. Asynchronous cells at 60% to 65% confluency were treated with 2.5μM MLN8054 inhibitor for 45 min.

### Yeast studies

#### Strains and Plasmids

The yeast *S. cerevisiae* strains used in this study are BY4741 (*MAT**a** leu2*Δ *met15*Δ *his3*Δ *ura3*Δ) and the doxycycline-sensitive yeast strain (*MAT**a** URA3::CMV-tTA his3–1 leu2–0 met15–0*) of YPR016C (from Horizon Discovery)^96^. The pRS315-*TIF6* plasmid was constructed by cloning the *TIF6* open reading frame plus 728 base-pairs of upstream promoter sequence and 433 base-pairs of downstream sequence into the XhoI/NotI sites of pRS315. The PCR primers used were 5’-CCG CTC GAG ACT ATG CGA GAT GCT ACC CC-3’ and 5’-AAG GAA AAA AGC GGC CGC GCC TTC AAA TGG TCT ACG TGC-3’. pRS315-TIF6-N106S and pRS315-TIF6-Y151A mutants were generated by Genscript.

#### Growth Assay

Yeast cells were transformed with either empty vector pRS315 or various TIF6 expression plasmids, using the LiAc/SS carrier DNA/PEG method^97^. Cells were grown in synthetic complete medium lacking leucine overnight, serially diluted, plated to either yeast peptone dextrose (YDP) or YPD plus 20 µg/ml doxycycline (from Sigma, D5207), grown at 30°C for 24 hours, and imaged.

#### Protein Analysis

Yeast cells transformed with either empty vector or various TIF6 expression plasmids were grown into mid-log phase and treated with 20 µg/ml doxycycline for 4 h. Cell pellets from about 10 OD600 cells were stored in –80°C, and proteins were extracted using the TCA acid extraction method and equalized after quantification, following the procedures described previously^98^. Whole cell lysates were resolved by SDS-PAGE as described above.

