## Supplementary figures for "Cell cycle-coupled eIF6 phosphorylation governs ribosomal subunit balance and mitotic exit"

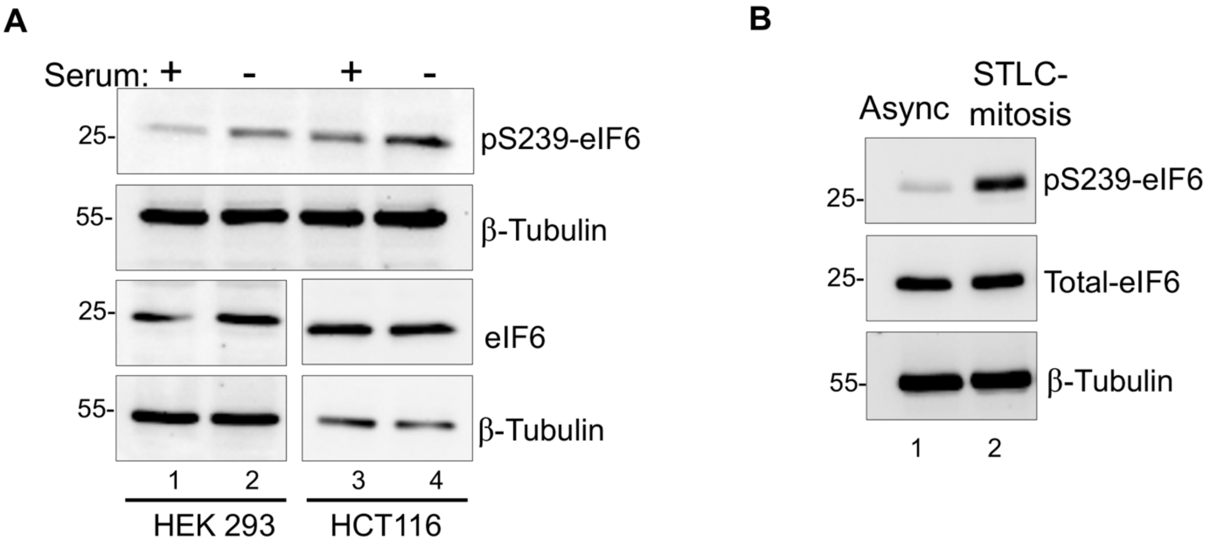


**Supplementary Figure 1. A)** Western blot analysis of HEK293 and HCT116 cells serum-fed or serum-starved for 20 hours. β-Tubulin probed as loading control. Data represent three independent experiments. **B)** Western blot represents HCT116 cells synchronized in mitosis with 5μM S-trityl-L-Cysteine (STLC) for 18 hours and collected by shake-off method. Molecular weight markers (kDa) denoted on all blots.

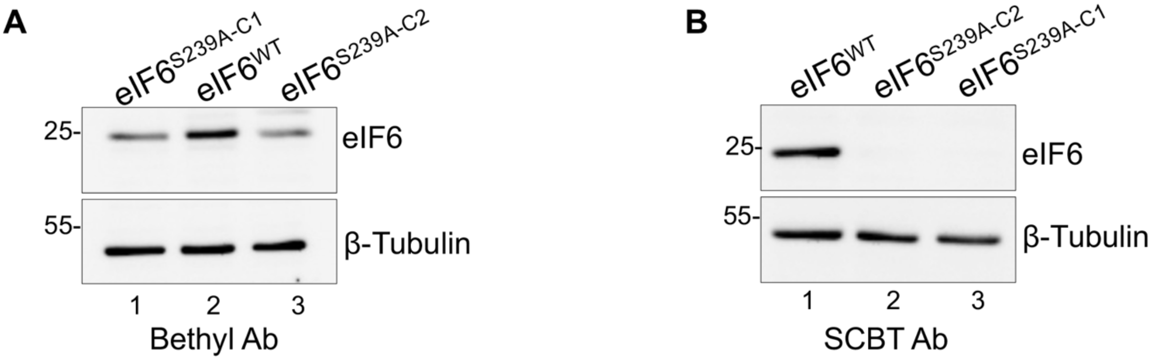


**Supplementary Figure 2. A)** Western blot analysis of total eIF6 levels in clones 1 and 2 of eIF6-S239A mutant relative to WT using another anti-eIF6 antibody (Bethyl). β-Tubulin probed as loading control. Data represent three independent experiments. **B**) Western blot represents total eIF6 levels in clones 1 and 2 of eIF6-S239A mutant relative to WT using Santa Cruz antibody (390441) showing that it does not recognize eIF6 modified at the S239 site in the C-tail of eIF6. Similar results were obtained with another SCBT antibody (390432), suggesting that antibodies have to be carefully screened when assessing the C-tail of eIF6. β-Tubulin probed as loading control. Data represent three independent experiments.

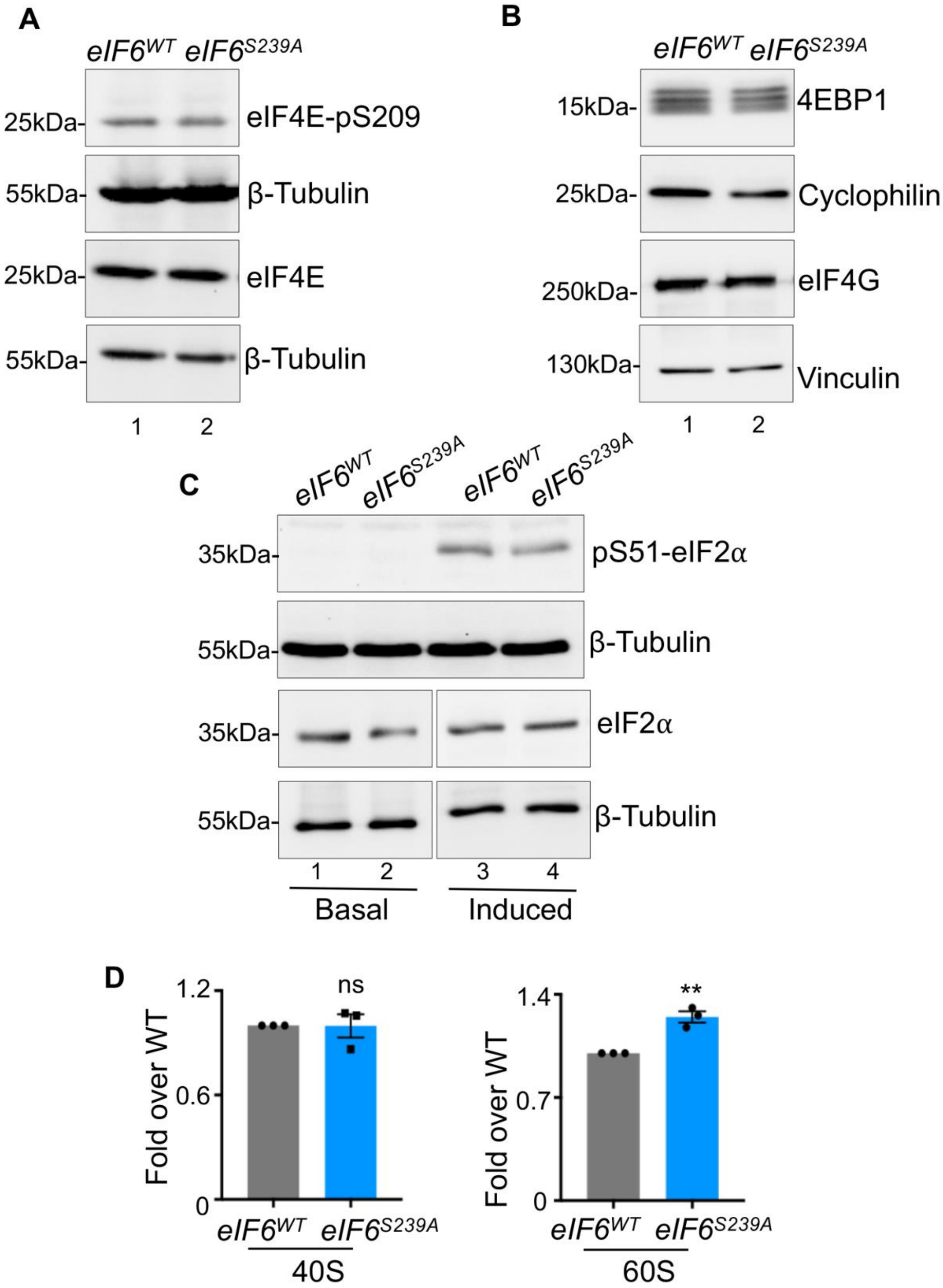


**Supplementary Figure 3. A, B and C)** Western blot analysis of key eIFs in asynchronous WT and S239A-mutant (C1) cells. Blots were probed with the indicated antibodies. β-Tubulin, Cyclophilin and Vinculin probed as loading controls. For analysis of induced phospho-Ser51 eIF2α levels (**C**), cells were treated with 4mM hydrogen peroxide for 1 hour. Data represent three independent experiments. **D)** Levels of 40S subunits and 60S subunits quantified from polysome profile analysis of asynchronous cells (main Figure 4). Data represent mean ± SEM of three independent experiments. $p=0.9701$ (ns=not significant ) for 40S and $p=0.0031$ for 60S determined by an unpaired two-tailed *t*-test.

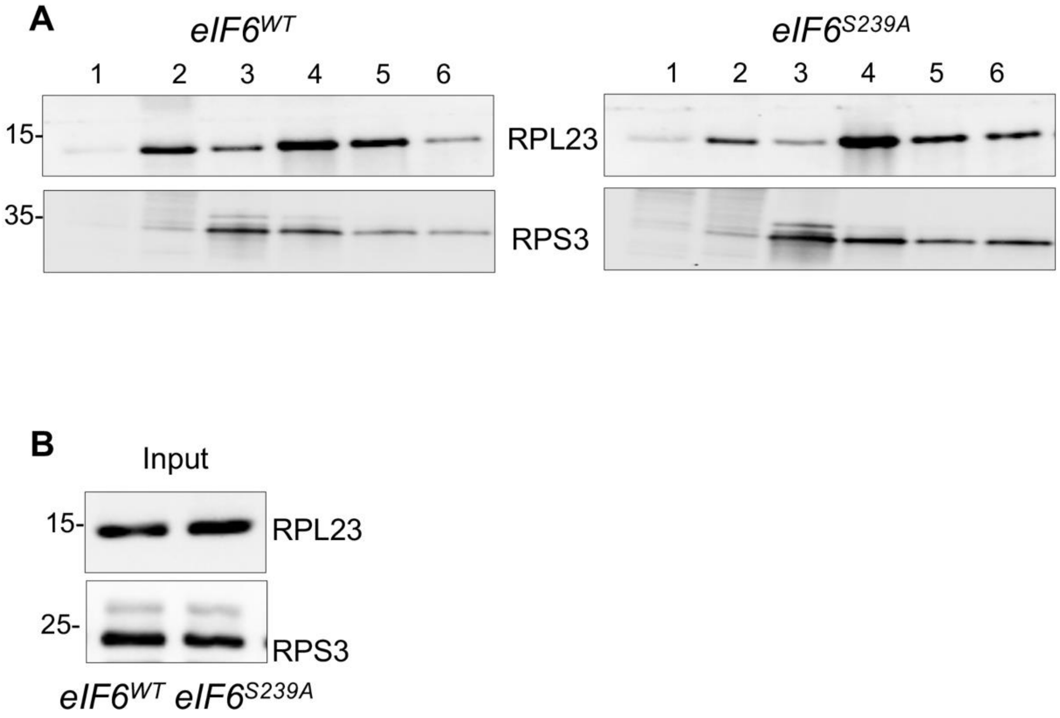



**Supplementary Figure 4. A and B)** Western blot analysis of fractions (1 through 6) from polysome profile analysis of asynchronous eIF6-WT and eIF6-S239A mutant cells represented in main Figure 4 **(A)** and corresponding inputs **(B)**. Blots were probed with the indicated antibodies. Data represent three independent experiments.

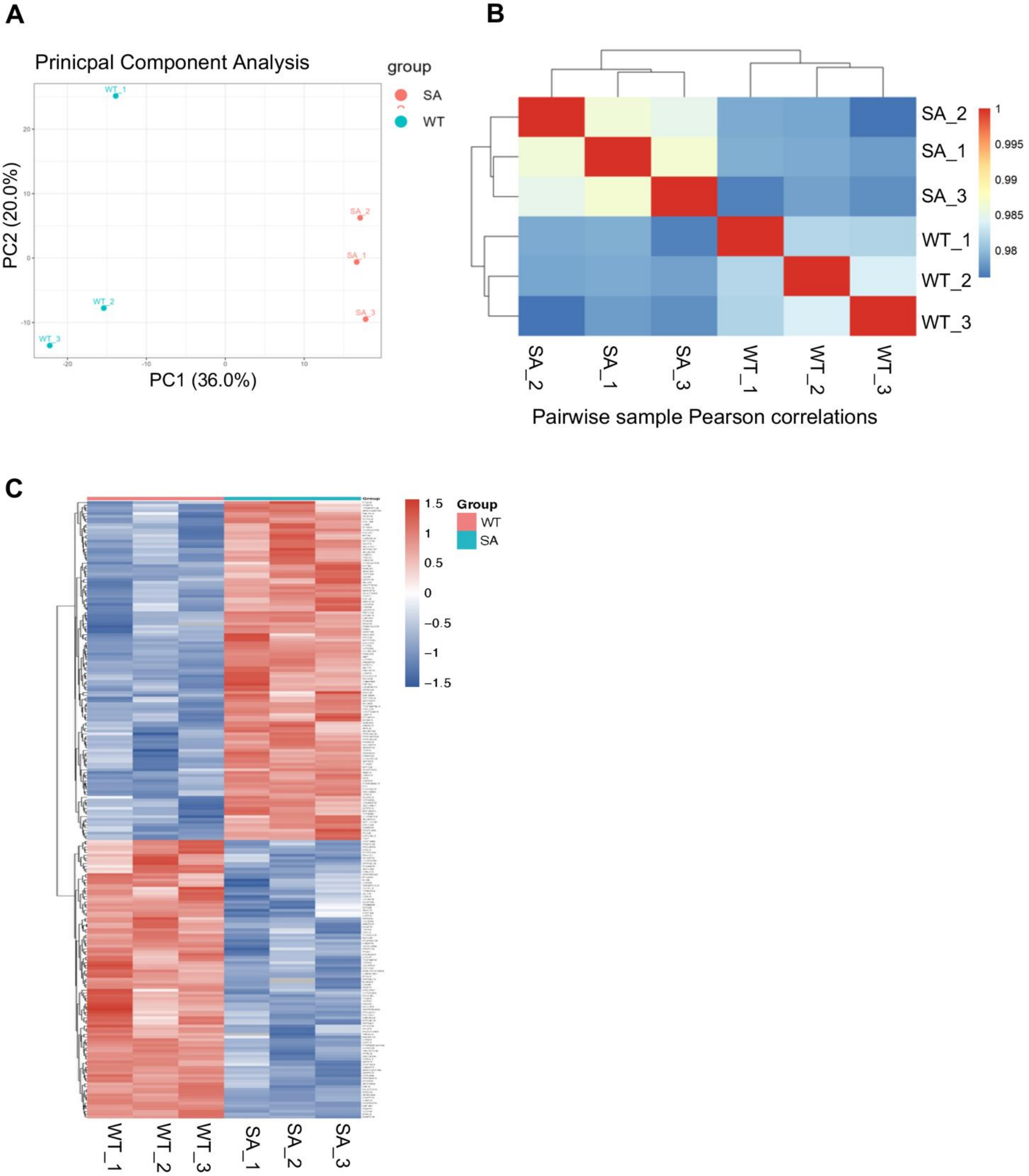


**Supplementary Figure 5. A) Sample-level assessment and differential protein abundance patterns in WT and SA cells. (A)** Principal component analysis of $log_2$-transformed normalized protein abundances, using retained proteins with observed values in all six samples. PC1 and PC2 explain 36.0% and 20.0% of the total variance, respectively. WT and SA samples separate along PC1. **(B)** Heatmap of pairwise sample Pearson correlation coefficients calculated using the same complete-case protein abundance matrix. Colors indicate Pearson correlation coefficients. **(C)** Heatmap of all 224 protein rows showing differential abundance at Benjamini–Hochberg-adjusted $P < 0.05$. Values represent row z-scores calculated from $log_2$-transformed abundances across the six samples. Red and blue indicate relatively higher and lower abundance within each protein, respectively; grey indicates missing values. Rows represent protein entries and are labelled with their corresponding gene symbols where available.

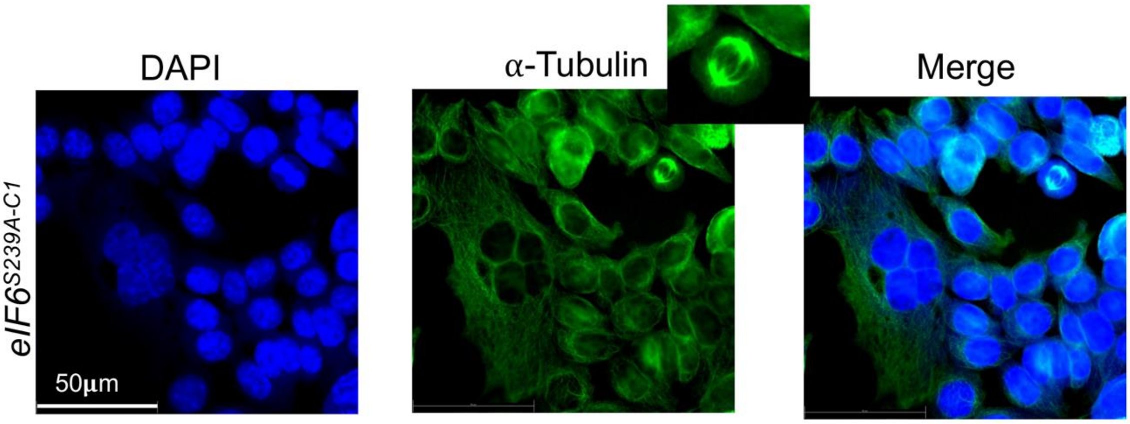


**Supplementary Figure 6.** Representative immunofluorescence image of eIF6-S239A clone-1 cells stained with DAPI (blue) or probed with anti- α-Tubulin antibody (green) and merged. Inset shows intact spindle alignment in metaphase, probed by α-Tubulin antibody. Data represent three independent experiments.

**A**

Kinase prediction based on motif analysis

**Site Sequence**

| position: | -7 | -6 | -5 | -4 | -3 | -2 | -1 | 0 | 1 | 2 | 3 | 4 | 5 | 6 | 7 |
|---|---|---|---|---|---|---|---|---|---|---|---|---|---|---|---|
| sequence: | I | A | T | S | M | R | D | S/T | L | I | D | S | L | T | |

| Kinase | Gene Name | Kinase Family | $Log_2$(Score) | Score Rank ↑ | Site Percentile | Percentile Rank |
|---|---|---|---|---|---|---|
| AURA | AURKA | Other | 3.8047 | 1 | 97.53 | 7 |

UniProt

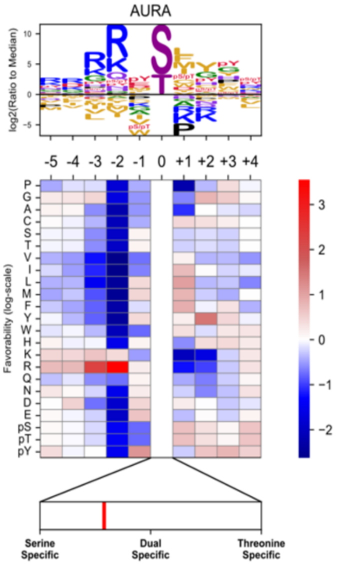



**B**

Kinase prediction based on motif analysis with phospho-priming at S243 site

**Site Sequence**

| position: | -7 | -6 | -5 | -4 | -3 | -2 | -1 | 0 | 1 | 2 | 3 | 4 | 5 | 6 | 7 |
|---|---|---|---|---|---|---|---|---|---|---|---|---|---|---|---|
| sequence: | I | A | T | S | M | R | D | S/T | L | I | D | pS | L | T | |

| Kinase | Gene Name | Kinase Family | $Log_2$(Score) | Score Rank ↑ | Site Percentile | Percentile Rank |
|---|---|---|---|---|---|---|
| GSK3B | GSK3B | CMGC | 6.0599 | 1 | 100 | 1 |
| GSK3A | GSK3A | CMGC | 4.4896 | 2 | 99.07 | 7 |

**Supplementary Figure 7. Context-dependent phosphorylation of eIF6. A)** Kinase prediction analysis based on the RDs/tL motif harboring the phospho-S239 site using phosphosite plus motif analysis (Cell Signaling) based on the study: *Johnson et.al., Nature volume 613, pages 759–766 (2023)*, indicates Aurora-A kinase as the top predicted kinase with the top score. **B)** Kinase prediction analysis based on the RDs/tL motif harboring the phospho-S239 site using phosphosite plus motif analysis (Cell Signaling) but assuming priming at the S243 site as determined during serum starvation conditions, indicates GSK3β and GSK3α as the top predicted kinases with top 2 scores. GSK3 is active under quiescence and serum-deprived states.

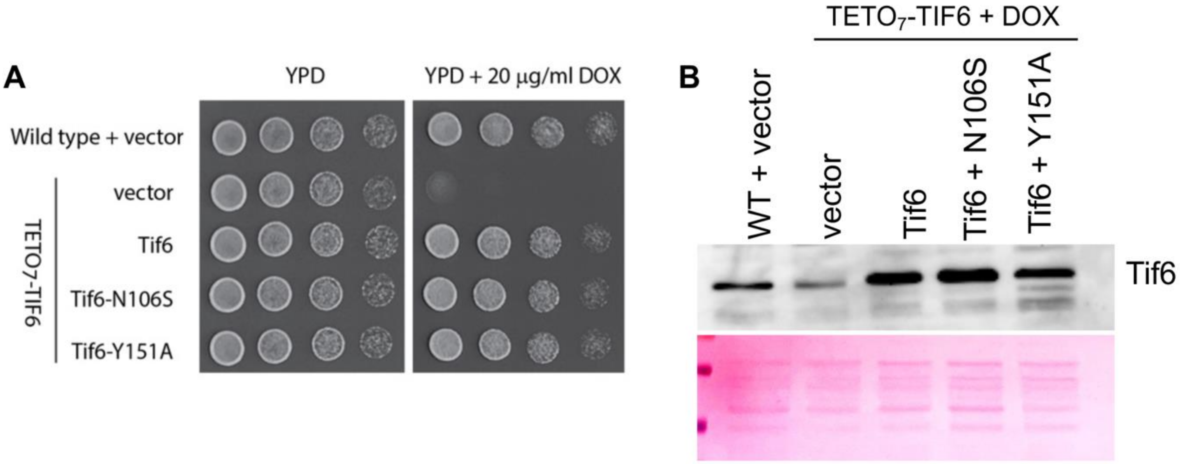



**Supplementary Figure 8. A)** Tif6-N106S and Tif6-Y151A, 60S-interaction site mutants, rescue the loss of Tif6 in yeast similar to WT. Yeast cells were transformed with either empty vector pRS315 or various *TIF6* expression plasmids. Cells were grown in synthetic complete medium lacking leucine overnight, serially diluted, plated to either yeast peptone dextrose (YDP) or YPD plus 20 µg/ml doxycycline (Sigma, D5207), grown at 30ºC for 24 hours, and imaged. **B)** Western analysis of protein expression in yeast cells transformed with either empty vector or various *TIF6* expression plasmids were grown to mid-log phase and treated with 20 µg/ml doxycycline for 4 h. Western blot on top and same blot stained with 0.5% Ponceau (bottom blot) as control. Blots were probed with anti-eIF6 antibody (Bethyl) that also recognizes Tif6, and antibody validated by probing recombinant Tif6 protein.

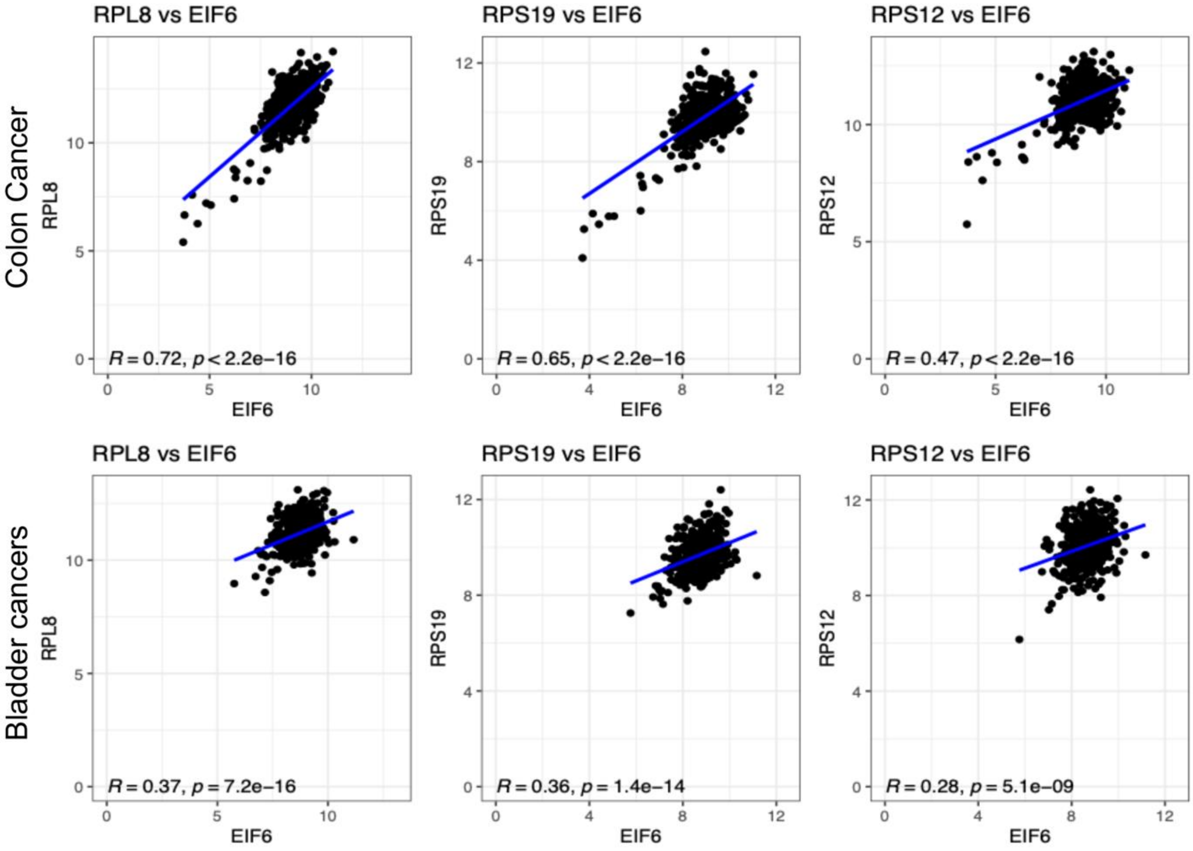


**Supplementary Figure 9.** Correlation analysis of gene expression of *EIF6* versus select *ribosomal proteins* of the large and small subunit in colon cancers and bladder cancers based on patient data from TCGA database indicates positive correlation.

| **Antibodies** | **Antibody dilution** | **Source** | **Cat #** |
|---|---|---|---|
| Rabbit monoclonal anti-eIF6 (D16E9) | 1:1000 (TBS-T) | Cell Signaling | 3833 |
| Rabbit polyclonal anti-eIF6 | 1:1000 (TBS-T) | Bethyl | A303-029A |
| Mouse monoclonal anti-eIF6[#] | 1:1000 (TBS-T) | Santa Cruz | 390441 |
| Mouse polyclonal anti-pS239-eIF6[*] | 1:2000 (1% milk in TBS-T) | Genscript | Custom |
| Mouse monoclonal anti-β-Actin | 1:30000 (TBS-T) | Cell Signaling | 3700 |
| Rabbit polyclonal anti-Cyclophilin | 1:1000 (TBS-T) | Cell Signaling | 2175 |
| Rabbit monoclonal anti-β-Tubulin (9F3) | 1:2000 (TBS-T) | Cell Signaling | 2128 |
| Mouse monoclonal anti-α-Actinin | 1:1000 (TBS-T) | Santa Cruz | 17829 |
| Rabbit monoclonal anti-RPS3 | 1:1000 (1% milk in TBS-T) | Bethyl | A303-840A |
| Rabbit polyclonal anti-RPL23 | 1:2500 (TBS-T) | Bethyl | A305-010A |
| Rabbit polyclonal anti-EFL1/EFTUD1 | 1:2500 (1% milk in TBS-T) | Bethyl | A305-854A |
| Rabbit polyclonal anti-SBDS | 1:1000 (TBS-T) | Bethyl | A305-018A |
| Rabbit polyclonal anti-p-eIF2α (Ser51) | 1:1000 (1% milk in TBS-T) | Cell Signaling | 9721 |
| Rabbit polyclonal anti-eIF2 | 1:1000 (1% milk in TBS-T) | Cell Signaling | 9722 |
| Rabbit monoclonal anti-4E-BP1 | 1:1000 (TBS-T) | Cell Signaling | 9644 |
| Rabbit polyclonal anti-eIF4G | 1:1000 (TBS-T) | Cell Signaling | 2498 |
| Rabbit polyclonal anti-p-eIF4E (Ser209) | 1:1000 (1% milk in TBS-T) | Cell Signaling | 9741 |
| Rabbit polyclonal anti-eIF4E | 1:1000 (1% milk in TBS-T) | Cell Signaling | 9742 |
| Mouse monoclonal anti-Topoisomerase-II β | 1:1000 (TBS-T) | BD Transduction | 611492 |
| Rabbit monoclonal anti-Vinculin | 1:2000 (TBS-T) | Cell Signaling | 13901 |
| Rabbit monoclonal anti-p-Histone H3 (Ser10) | 1:1000 (1% milk in TBS-T) | Cell Signaling | 53348 |
| Rabbit monoclonal anti-RPS4Y1 | 1:1000 (0.5% milk in TBS-T) | Cell Signaling | 64468 |
| Rabbit polyclonal anti-eIF5B | 1:1000 (TBS-T) | Bethyl | 301-745 |
| Rabbit monoclonal anti-Aurora A | 1:1000 (TBS-T) | Cell Signaling | 14475 |
| Rabbit monoclonal anti-p-PLK1 (T210) | 1:1000 (TBS-T) | Cell Signaling | 9062 |
| Rabbit polyclonal anti-NOC4L | 1:1000 (0.5% milk in TBS-T) | Sigma | HPA053424 |
| Mouse monoclonal anti-Nop14 | 1:1000 (0.5% milk in TBS-T) | Santa Cruz | 398724 |
| Rabbit monoclonal anti-α-Tubulin (11H10) | 1:45 (detailed in methods) | Cell Signaling | 2125 |

### This antibody does not recognize eIF6 protein when S239 residue is modified in the C-tail.

*Secondary antibody to target phospho-S239 eIF6 was diluted in 1% milk dissolved in TBS-T buffer.

**Supplementary table 1.** List of antibodies used in this study with catalog numbers and sources.
